# Combining tRNA-binding and Active-site Engineering Improves Incorporation of Secondary Amine Noncanonical Amino Acids

**DOI:** 10.64898/2026.12.24.776623

**Authors:** Jan Hendrik Illies, Alejandro Gran-Scheuch, Ivana Drienovská

**Affiliations:** Department of Chemistry and Pharmaceutical Sciences Vrije Universiteit Amsterdam De Boelelaan 1108, 1081HV Amsterdam, The Netherlands; Amsterdam Institute of Molecular and Life Sciences (AIMMS) Vrije Universiteit Amsterdam De Boelelaan 1108, 1081HV Amsterdam, The Netherlands

## Abstract

Noncanonical amino acids that bear secondary amine functionality, such as N^6^-(L-prolyl)-L-lysine (LProK) and N^6^-(D-prolyl)-L-lysine (DProK), have demonstrated significant potential to act as organocatalysts in defined protein environments. This enables asymmetric reactions, including Michael additions, transfer hydrogenations, and nitrocyclopropanations. Their genetic incorporation relies on the pyrrolysyl-tRNA synthetase PylRS/tRNA_Pyl_^CUA^ orthogonal translation system, which is derived from *Methanosarcina* species. However, previous studies employing wild-type and engineered PylRS variants for the incorporation of DProK and LProK have required substrate concentrations of 1–15 mM. Given the considerable costs associated with ncAA synthesis, improving incorporation efficiency at reduced substrate concentrations is essential. Here, we combined engineering of the tRNA-binding region and the catalytic domain of pyrrolysyl-tRNA synthetase to improve LProK and DProK incorporation. Using a fluorescence-based assay, we identified variants giving higher ncAA-dependent reporter expression with DProK and LProK at 1 mM. The optimized variants were subsequently validated by incorporating both ncAAs into a relevant model protein, which demonstrated up to 3-fold higher protein yields.

## Introduction

The genetic incorporation of secondary-amine-bearing noncanonical amino acids (ncAAs) enables asymmetric aminocatalysis within a defined protein environment.^1,2^ The design of these ncAAs is inspired by organocatalysts, which can facilitate controlled stereochemical reactions toward enantioenriched products.^3^ The Jørgensen-Hayashi and MacMillan catalysts, for instance, have been used to synthesize a broad range of drug precursors.^4,5^ Inspired by the design of these catalysts, the ncAAs N^6^-(D-prolyl)-L-lysine (DProK, **1**), N^6^-(L-prolyl)-L-lysine (LProK, **2**), and L-thiazolidine-L-proline were synthesized and incorporated into protein scaffolds to engineer artificial enzymes. These were subsequently applied in the iminium-ion-mediated Michael addition of nitromethane to *E*-cinnamaldehyde,^1,6^ the reduction of α,β-unsaturated aldehydes and stereoselective transfer hydrogenation,^2^ as well as the asymmetric nitrocyclopropanation of α,β-unsaturated aldehydes.^7^

In both traditional organocatalysts and protein scaffolds bearing ncAAs, the secondary amine reacts with an α,β-unsaturated aldehyde to form an iminium ion. This positively charged species (C=N^+^) lowers the LUMO energy of the β-carbon, making it more electrophilic than the free carbonyl compound. A nucleophile then attacks the activated β-carbon, where the bulky substituents of the chiral catalyst shield one face of the iminium ion, directing the enantioselective attack. Subsequently, the iminium ion is hydrolyzed, releasing the chiral aldehyde product and regenerating the free amine catalyst.^3,8-10^

The genetic incorporation of LProK and DProK ncAAs offers a suitable approach to install this type of catalysis in a defined protein environment.^11^ Previous studies on the incorporation of DProK and LProK have identified various suitable scaffolds for creating an appropriate protein environment, including the lactococcal multidrug resistance regulator (LmrR),^1,2,6^ the nucleotide-binding dihydrofolate reductase,^2^ the designer protein RA95.5-8,^7^ and the thermophilic old yellow enzyme (TOYE) of *Thermoanaerobacter pseudethanolicus* E39.^1^ For the incorporation, an orthogonal translation system (OTS) is commonly used, consisting of an orthogonal aminoacyl-tRNA synthetase (aaRS) and an orthogonal tRNA. The tRNA bears a CUA anticodon, which recognizes the amber stop codon (UAG), enabling its suppression. This system enables the aaRS to charge the orthogonal tRNA with the ncAA.^12^ A widely used example is the pyrrolysyl-tRNA synthetase PylRS/tRNA_Pyl_^CUA^ OTS, derived from archaeal organisms including *Methanosarcina barkeri* and *Methanosarcina mazei*. To date, more than 340 different ncAAs have been incorporated using these OTSs.^13^

PylRS facilitates a two-step catalytic mechanism. First, pyrrolysine is activated by ATP in an adenylation reaction. The resulting aminoacyl-adenylate intermediate then serves as a substrate for aminoacylation of the tRNA, yielding aminoacyl-tRNA.^14^ Structurally, *Mm*PylRS and *Mb*PylRS consist of two conserved domains connected by a flexible linker: an N-terminal domain (NTD) of approximately 90 amino acids, and a C-terminal domain (CTD) of approximately 270 amino acids, which contain the catalytic sites. The tRNA-binding domain (TBD) encompasses the NTD, the linker region, and part of the CTD, comprising approximately 240 amino acids in total (**Figure 1c**).^15,16^

**Figure 1:**
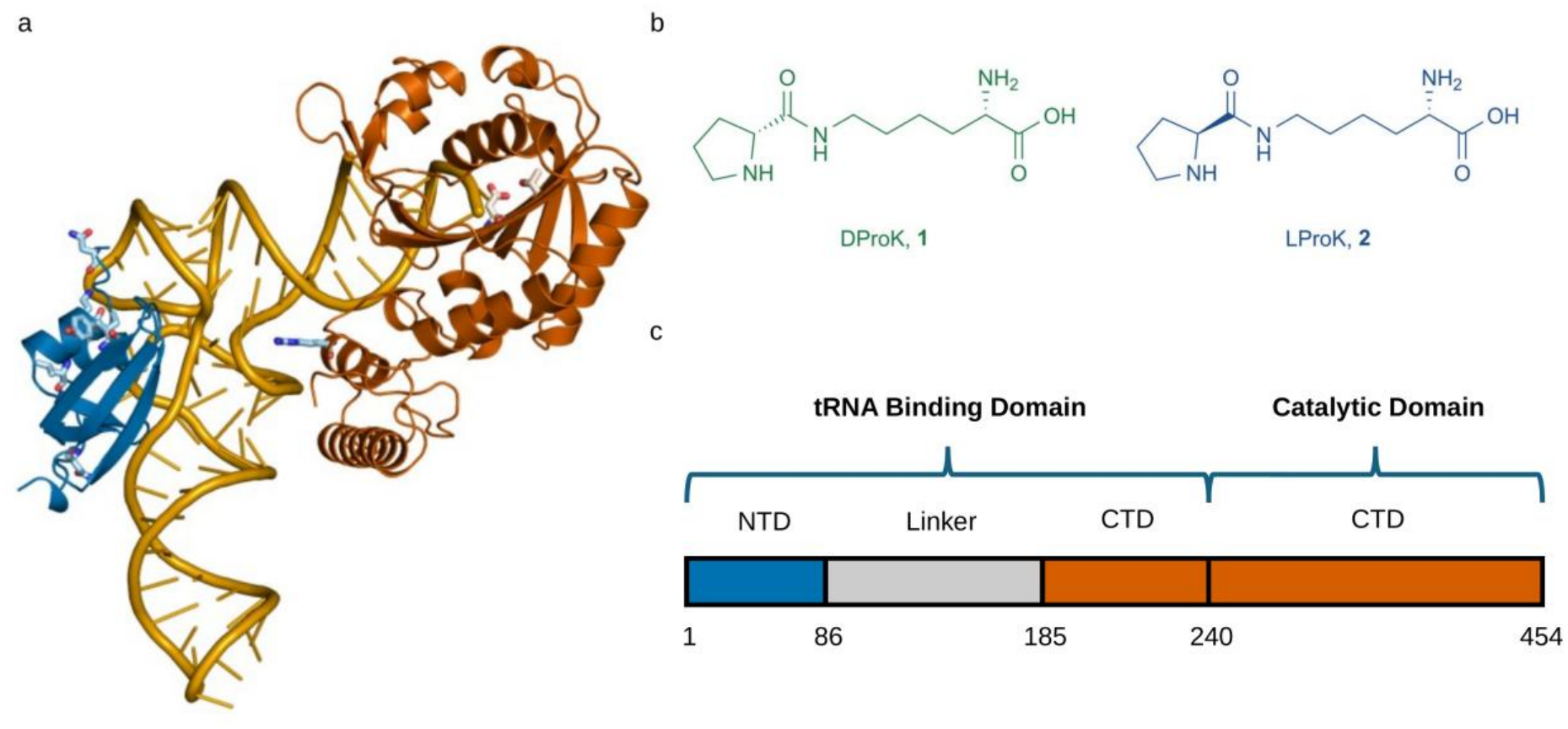
**(a)** Structure prediction of our best-performing variant for LProK incorporation called Com2_DT co-folded with *M. mazei* tRNA_Pyl_^CUA^ by AlphaFold 3.0. The linker between N-terminal-domain (NTD, blue) and C-terminal-domain (CTD, orange) is not depicted due to low prediction confidence. The tRNA binding domain (TBD) mutations D2N, N7Y, V31I, T56P, R61K, H62Y, H63L, K67N, V74W, T122S and S193R are highlighted in light blue sticks. The tRNA is shown in yellow, and the catalytic-domain mutations N346D and C348T are highlighted in light orange sticks. (**b**) Structures of N^6^-(D-prolyl)-L-lysine (DProK, **1**), N^6^-(L-prolyl)-L-lysine (LProK, **2). (c**) Graphical representation of tRNA binding domain, catalytic domain, NTD, linker and CTD with their approximate amino acid length in *M. mazei* PylRS.

DProK and LProK incorporation has been previously investigated using different PylRS variants and expression conditions. Wild-type *Mb*PylRS has been employed at substrate concentrations ranging from 5 to 15 mM, successfully achieving incorporation under these conditions.^1,6^ CTD active-site mutations originally identified for L-thiazolidine-L-proline incorporation in *M. barkeri* PylRS (D267S, C313V, M315F and D344G) were subsequently evaluated for DProK and LProK incorporation, demonstrating activity at a reduced substrate concentration of 1 mM.^2^ Similarly, an *Mm*PylRS variant bearing three TBD mutations (R61K, H63Y and S193R) has also been reported to incorporate DProK efficiently at 1 mM.^7^ Notably, none of these studies reported the yields of the resulting proteins.

However, efficient incorporation of ncAAs with high protein yields is essential because of the associated costs, and the effort-to-cost ratio should always be considered. A study by Anderhuber *et al*. demonstrated that using an ncAA costing 25€ in an industrial-scale fermentation of 10 m^3^ would incur costs of around five million euros for the ncAA alone.^17^ There are some opportunities to lower these costs. The gold standard would be to produce ncAAs using metabolic precursors *in vivo*.^18,19^ Another more widely employed option is to reduce the required ncAA concentration to lower the necessary amount and thus reduce the costs.^13^

To improve the incorporation efficiency of LProK and DProK, we engineered both the tRNA-binding and the catalytic domain of PylRS, combining variant screening with rational design. Candidate variants were first compared in a fluorescence-based amber-suppression assay as a proxy for incorporation efficiency, and the best variants were then used to incorporate each ncAA into TOYE at 1 mM, where final protein yields were determined. The eleven-mutation tRNA-binding-domain framework (Com2) used in the second part of this study was developed by Zhang *et al*.^15^ for other ncAAs. The contribution of the present work is identifying ncAA-specific substitutions in the catalytic domain, evaluating them in combination with this framework for DProK and LProK, and determining protein yields for these ncAAs, which, to our knowledge, have not been reported previously.

## Results and Discussion

Aiming to improve the efficiency with which *Mb*PylRS incorporates the secondary amine-bearing ncAAs DProK and LProK, our first step was to establish a suitable OTS screening system. Initial studies within our group used the D4 OA12 vector system^6^ to investigate different positions in the synthetase for improved incorporation efficiency, identifying a C313T mutation as beneficial for LProK incorporation. However, the D4 OA12 vector system is suboptimal for efficient screening of aaRS mutations, as it requires the cells to harbor two separate plasmids encoding the aaRS and the orthogonal tRNA, respectively. To consolidate the system into a single vector, we transitioned to the pEVOL backbone. The pEVOL vector originally harbors two copies of the PylRS gene, one under the control of the constitutive PglnS promoter and one under the inducible ParaBAD promoter.^20^ To simplify mutagenesis, a single-copy variant (pEVOL_1c) was derived from the original pEVOL construct (containing two copies) by removing the constitutively expressed synthetase cassette.

The three beneficial *Mb*PylRS TBD mutations (R61K, H63Y and S193R) identified by Jiang *et al*.^21^ were introduced into the pEVOL_1c backbone alongside the previously identified C313T CTD mutation as an ordered construct. This yielded the 4x variant, which was used as the basis for all subsequent CTD screening, as described below. To enable direct comparison with a previously published study incorporating LProK and DProK,^7^ an additional variant bearing only the three TBD mutations was constructed and designated 3x. This variant was later used as a benchmark against the final optimized variants. Initial screening within the 4x system applied NNK libraries to the following positions in the CTD of *Mb*PylRS: A267, L270, Y271, L274 and W382 (**Figures S1–S6**). However, the library screening yielded many false-positive variants.

Therefore, a more targeted strategy was sought. Consulting a comprehensive review containing the most frequently mutated positions across PylRS variants reported in the literature,^13^ position N311 was identified as a residue that had previously been recurrently mutated for other ncAAs, but not targeted by our group. The reported substitutions were typically to Ala, Gly and Met, indicating that enlarging the pocket size might be of importance. To minimize the risk of false positives and systematically assess the role of residue properties at this position, a panel of ten amino acids (including parental asparagine) was tested for the position N311. These residues spanned a range of distinct physicochemical properties, including aromatic, charged, polar, and hydrophobic residues of varying sizes. The variants were screened using a fluorescence-based sfGFP amber suppression assay. In this assay, each PylRS variant is co-expressed in *Escherichia coli* BL21(DE3) alongside an sfGFP reporter construct containing an amber stop codon at position 150. This ensures that fluorescence is detected when the amber stop codon is successfully suppressed, either through ncAA incorporation or misincorporation with a canonical amino acid. Normalizing sfGFP fluorescence intensity to A_600_ corrects for differences in cell density between wells. This approach enables high-throughput comparison of amber suppression in a 96-deep-well plate format. Negative controls lacking ncAA were included to account for background amber read-through (**Figure 2**). Absolute normalized fluorescence values differ between independent experiments for the same construct, which may reflect differences in culture state or stock solutions of the hygroscopic ncAAs in this whole-cell assay. Variants are therefore compared within a single experiment (one assay plate), but the background-corrected ratios between variants were similar in independent experiments for the 5x-to-4x ratio for LProK and for DProK at 1 mM (**Table S7**). The 5x-to-4x ratio for DProK at 5 mM was an exception (0.11 in **Figure 2a** and 0.71 in **Figure 4a**): the background-corrected signal for 5x in Figure 2 was close to zero, making the ratio imprecise, but 5x was lower than 4x in both experiments.

**Figure 2.**
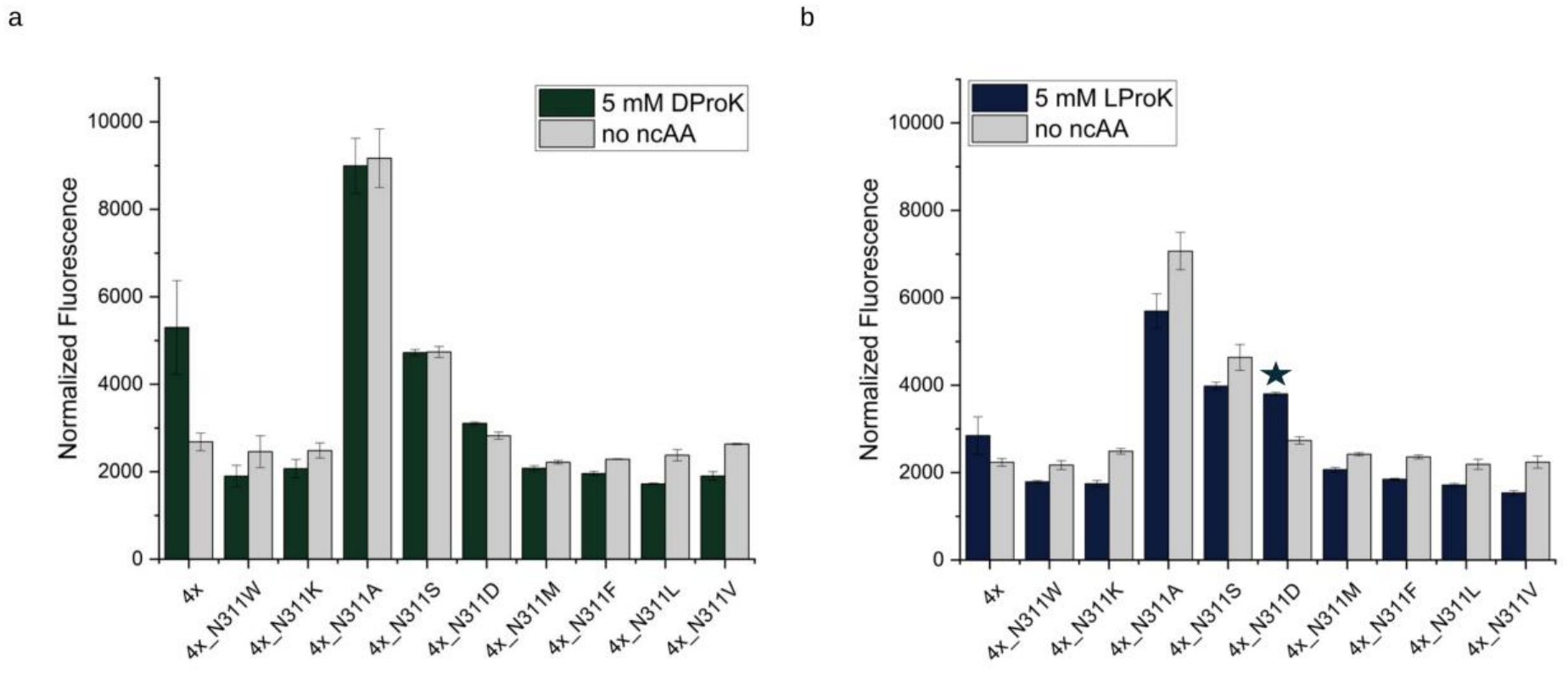
Screening of 4x_N311 mutations based on sfGFP fluorescence intensity. The 4x_N311W/K/A/S/D/M/F/L/V variants were screened with 5 mM DProK (a) and 5 mM LProK (b). The selected variant is marked with a star. Data represent the mean of biological triplicates from a single experiment; error bars indicate standard deviation.

Two mutations at 4x_N311 were notable. The 4x_N311A variant showed a higher normalized fluorescence for both LProK and DProK. However, this gain was accompanied by increased fluorescence in the no-ncAA control, consistent with reduced selectivity for the ncAA (for example, through charging with canonical amino acids). Attempts to reduce this background by introducing additional mutations at the neighboring T313 residue were unsuccessful (**Figure S7**), and this variant was not pursued further. In contrast, 4x_N311D (later referred to as 5x) demonstrated improved incorporation efficiency specifically for LProK with the no-ncAA background remaining low, making it a promising candidate for further evaluation, while it was detrimental for DProK incorporation. Because T313, which is already substituted from the wild-type cysteine in our improved variant, is located adjacent to N311, we hypothesized that alternative substitutions at this position might further enhance LProK incorporation. However, none of the tested variants resulted in a further increase in activity (**Figure S8**). To complement these experimental findings with a structural perspective, molecular docking was performed to visualize how LProK and DProK are accommodated within the engineered binding pocket.

The N346D/C348T double mutant, corresponding to the CTD mutations of the 5x variant, was used for LProK docking, while the C348T single mutant, corresponding to the CTD mutations of the 4x variant, was used for DProK docking. The crystal structure of *Mm*PylRS in complex with pyrrolysyl-AMP (PDB: 2Q7H) served as the starting receptor. The crystallographic ligand is pyrrolysyl-AMP, whereas LProK and DProK are free amino acids. Free pyrrolysine was therefore re-docked into the unmutated receptor and compared with the pyrrolysyl moiety of the crystallographic ligand. The top-ranked pose was in close visual agreement with the crystallographically observed binding mode, supporting the general suitability of the docking protocol for the ligands and binding site considered here. The binding pocket is lined by residues A302, L305, Y306, L309, and W417, alongside the mutated positions N346 and C348, corresponding to N311 and C313 in *Mb*PylRS, all of which were targeted during the engineering campaign described above. Residue numbering throughout follows the *Mm*PylRS convention, as the structural model is derived from the mazei enzyme.

LProK docked into the modeled N346D/C348T pocket revealed polar interactions with both N346D and C348T, offering a possible structural rationalization for the beneficial effect of both substitutions on LProK incorporation (**Figure 3a**). In contrast, DProK docked into the modeled C348T pocket did not reveal a clear polar interaction with C348T, and the structural basis for the modest beneficial effect of this substitution on DProK incorporation therefore remains unclear from the docking analysis alone (**Figure 3b**). Given the inherent limitations of rigid-receptor docking in representing binding pocket flexibility, these results are best interpreted as a qualitative, hypothesis-generating visualization rather than a definitive mechanistic explanation. Collectively, the docking results illustrate how LProK and DProK are accommodated within their respective optimized binding pockets and suggest that the two stereoisomers adopt distinct binding geometries within the active site, consistent with their differing CTD mutation requirements observed experimentally.

**Figure 3.**
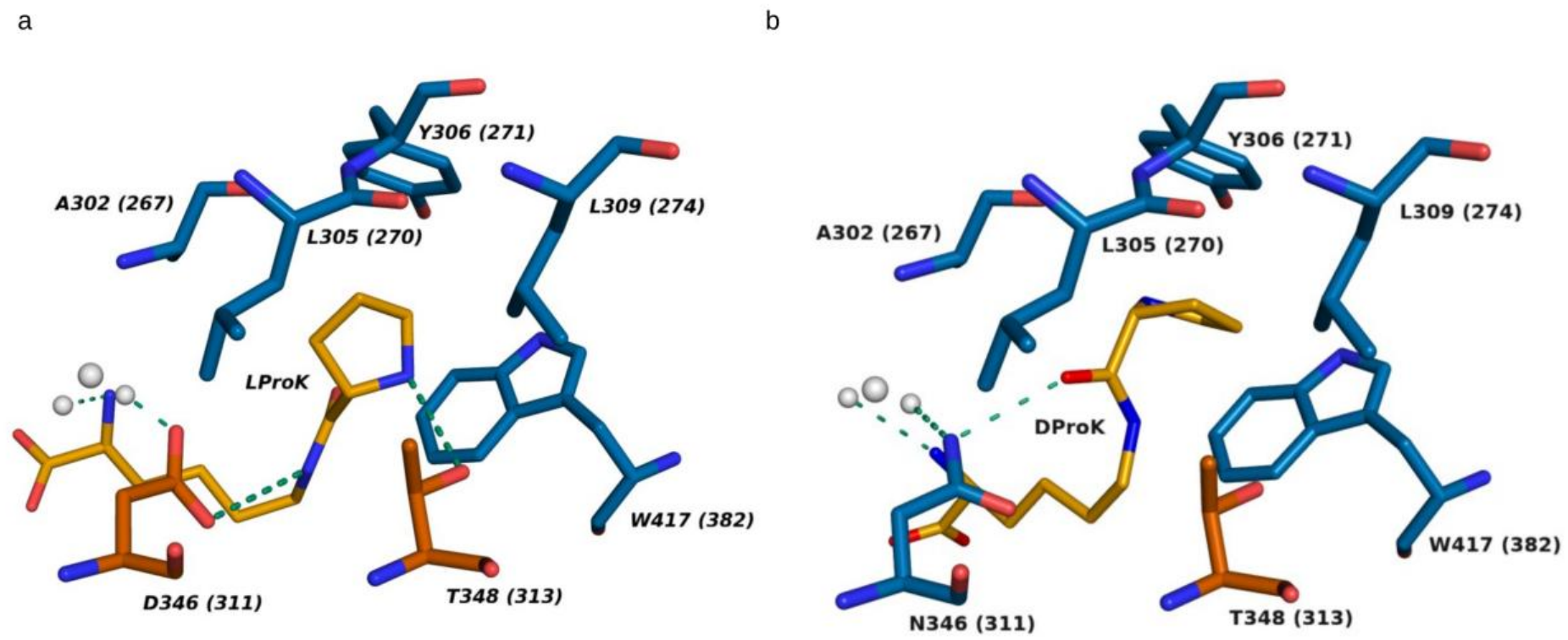
Docking of the respective ligand into the CTD binding pocket of *M. mazei* PylRS (PDB: 2Q7H). (a) LProK docked into the N346D/C348T double-mutant pocket, with N346 and C348 in the crystal structure mutated *in silico* to Asp and Thr, respectively. (b) DProK docked into the C348T single-mutant pocket, with only the C348 position *in silico* mutated to Thr, while N346 remains unmutated. In both panels, the positions targeted during this study are depicted as sticks in blue, mutations that led to increased activity are depicted in orange, and polar interactions with the ligand are depicted in turquoise. *M. barkeri* residue numbering is given in brackets behind the *M. mazei* numbering.

Given that most accessible CTD active-site positions had been addressed, attention turned to the TBD as a means of further enhancing incorporation efficiency. A recent study by Zhang *et al*. reported a machine learning-guided engineering framework applied to the TBD of *Mm*PylRS, yielding a variant (called Com2-WT in the original report and designated Com2_NC here), carrying eleven TBD mutations (D2N, N7Y, V31I, T56P, R61K, H62Y, H63L, K67N, V74W, T122S and S193R).^15^ For the structurally related ncAA Boc-lysine, this variant achieved a 40.2-fold increase in normalized fluorescence relative to wild-type *Mm*PylRS. Notably, the three TBD substitutions previously identified by Jiang *et al*.^21^ (R61K, H63Y, and S193R) served as part of the mutational basis for the machine learning approach. Com2-WT retains R61K and S193R, but carries H62Y together with H63L, rather than the H63Y of the Jiang variant. While Zhang *et al*. focused on different ncAAs, the conserved CTD active site between *Mm*PylRS and *Mb*PylRS prompted us to investigate whether combining the Com2-WT TBD mutations with our previously identified CTD substitutions could produce a variant that is more effective at incorporating LProK and DProK.

To this end, a construct was designed that encodes the full *Mm*PylRS Com2-WT sequence, supplemented with our two beneficial *Mb*PylRS CTD mutations (N311D and C313T), which correspond to N346D and C348T in *Mm*PylRS numbering. This construct was then cloned into the pEVOL_1c backbone to yield Com2_DT. A variant carrying only the C348T substitution, Com2_NT, was generated by site-directed mutagenesis. It was hypothesized that this variant would be optimal for DProK incorporation by analogy with the role of C313T in our *Mb*PylRS system. The Com2_NC construct, which retains the Com2 TBD mutations but does not include any CTD modifications, was included as a control to isolate the contribution of our CTD findings from the TBD improvements described by Zhang *et al*.^15^ Additionally, Com2_MbAdapt was generated by transferring the Com2-WT TBD substitutions into our pEVOL_1c_MbPylRS backbone. Nine of the eleven substitutions were introduced (D2N, D7Y, V31I, T56P, R61K, H62Y, H63L, K67N, V74W; position 7 is Asp in MbPylRS), T122S is already present in MbPylRS (Ser121), and S193R (Ser158 in MbPylRS) was not transferred. Initial testing of Com2_MbAdapt and Com2_DT revealed lower activity than the existing *Mb*PylRS variants 4x and 5x (**Figure S9**). This was attributed to incompatibility between the Com2-WT TBD mutations and the *Mb*PylRS tRNA present in the pEVOL vector, despite there being only a single nucleotide difference between the two tRNA sequences (G in *Mb*PylRS versus A in *Mm*PylRS; **Figure S10**). Following correction of this position by site-directed mutagenesis, both variants were re-evaluated. The activity of Com2_DT was higher with the corrected tRNA (**Figure S9**), consistent with this interpretation. Com2_MbAdapt, as listed in **Table S8** and included in **Figure 4**, carries the native *M. barkeri* tRNA. Initial evaluation of Com2_MbAdapt for LProK incorporation showed no improvement in normalized fluorescence relative to the 5x variant, indicating that transfer of the Com2 TBD mutations onto the *Mb*PylRS background did not confer an additional benefit over the CTD mutations alone in this context. Given this result, adaptation of Com2_MbAdapt for DProK incorporation was not pursued further; instead, the *mazei*-derived Com2_NT construct was evaluated directly for DProK incorporation, alongside Com2_DT for LProK. Com2_NC, which carries the WT sequence for the CTD, was included as a control (**Figure 4**). The substitutions, residue numbering, and cognate tRNA of all constructs are listed in **Table S8**.

All variants were assessed using the sfGFP amber suppression assay at ncAA concentrations of 1 and 5 mM (**Figure 4**). At 1 mM DProK, Com2_NT showed approximately 27% higher background-corrected normalized fluorescence than Com2_NC and approximately 1.7-fold higher than the 3x control (Welch’s t-test^22^ on the three biological replicates: p = 0.06 and p = 0.01, respectively). Similar background-corrected ratios were obtained in an independent experiment (1.17 and 1.70, respectively; p = 0.19 and p = 0.02; **Figure 5; Table S7**). The gain over Com2_NC is therefore regarded as modest. Interestingly, Com2_NT exhibited similar normalized fluorescence at both concentrations, suggesting that the suppression efficiency at 1 mM was sufficient to achieve a comparable protein production to that obtained at higher ncAA concentrations. At 5 mM, however, differences between the variants were less pronounced, which could indicate the incorporation machinery becoming saturated. For LProK, Com2_DT was the best-performing variant, showing a background-corrected normalized fluorescence 2.8-fold higher than that of 4x and 3.5-fold higher than that of Com2_NC at 1 mM (Welch’s t-test: p = 0.005 and p = 0.002, respectively). A similar trend was observed at 5 mM (2.9-fold relative to 4x and 2.5-fold relative to Com2_NC; p = 0.009 and p = 0.005, respectively), though the overall normalized fluorescence values were higher at this concentration, which is consistent with the idea that the concentration of ncAAs affects the efficiency of incorporation. The advantage of Com2_DT over 4x was reproduced in an independent experiment at 5 mM (4.1-fold, compared with 2.9-fold in **Figure 4**; **Figure S9**; **Table S7**). Taken together, these results establish Com2_DT and Com2_NT as the lead variants for LProK and DProK incorporation, respectively, and confirm that combining the Com2-WT TBD framework with our CTD mutations yields a combined improvement in incorporation efficiency. Because the synthetase background and the cognate tRNA differ between the *M. barkeri*- and *M. mazei*-derived variants, the contributions of the individual substitutions cannot be fully separated. The improvements are therefore described as combined, without claiming synergy between the individual substitutions. Within these limits, the comparisons suggest that the contributions of the Com2 framework and of the CTD substitutions are specific to the ncAA. For LProK, the Com2 framework alone (Com2_NC) did not differ detectably from 4x (0.8- and 1.2-fold at 1 and 5 mM; p = 0.44 and p = 0.53), whereas Com2_DT exceeded 5x, which carries the same CTD substitutions, by 1.6- and 1.7-fold at 1 and 5 mM (p = 0.01 and p = 0.02) and by 2.5-fold in the independent experiment (**Figure S9; Table S7**; p = 0.05). The gain from the framework was therefore observed only together with the CTD substitutions. For DProK, the framework alone gave 1.34- and 1.45-fold higher background-corrected fluorescence than 3x (**Figures 4** and **5**; p = 0.07 and p = 0.02), and the C348T substitution added a further 1.3- and 1.2-fold.

**Figure 4:**
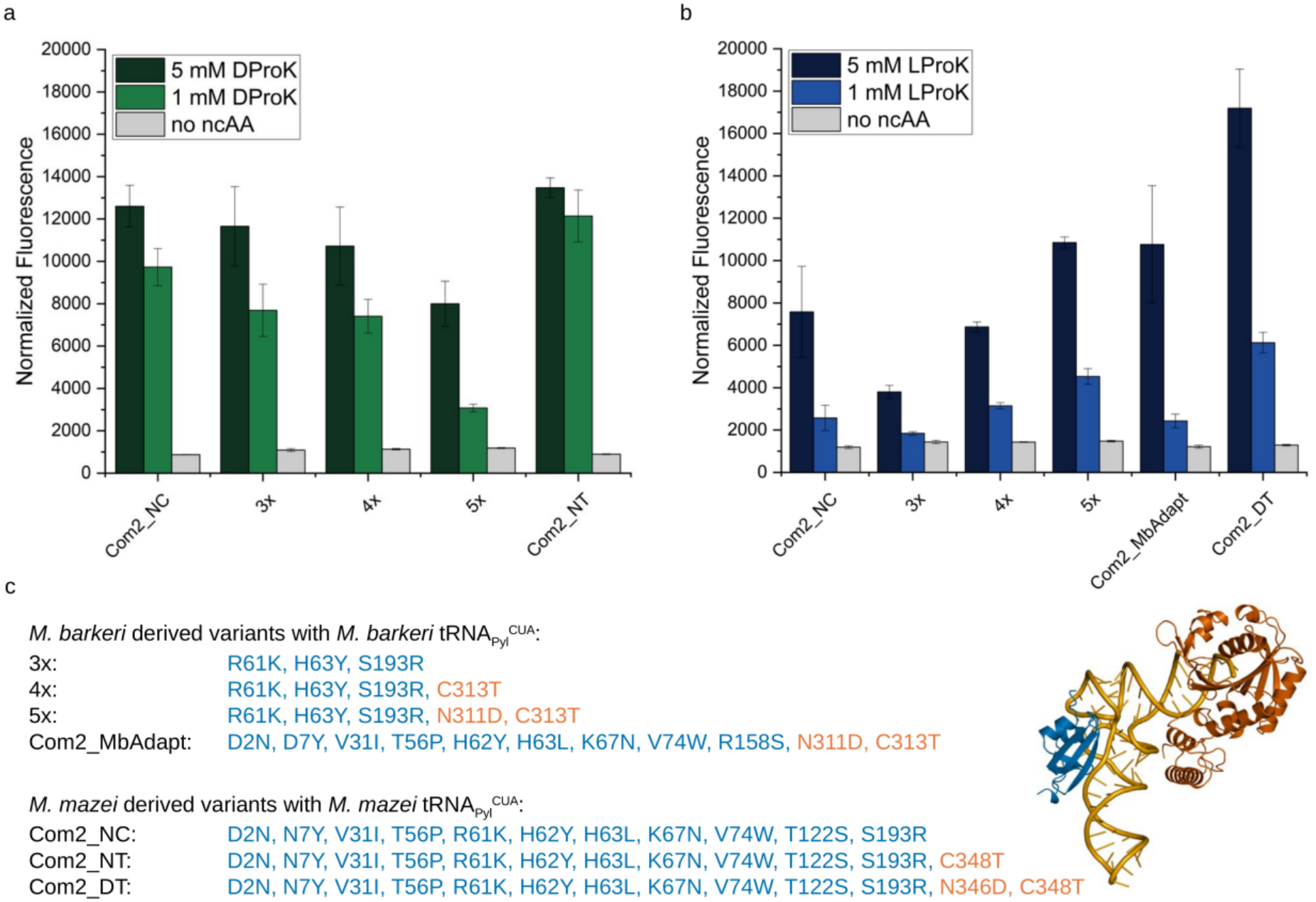
Fluorescence-based comparison of variants for DProK (a) and LProK (b) incorporation at levels of 5 and 1 mM ncAA. The *M. barkeri* variants 3x, 4x, and 5x, Com2_MbAdapt are compared with the *M. mazei* derived variants Com2_NC, Com2_NT, and Com2_DT. Data represent the mean of biological triplicates from a single experiment; error bars indicate standard deviation. Gray bars show the no-ncAA controls. Absolute values are specific to this experiment; ratios between variants from independent experiments are given in Table S7. Com2_NC carries the eleven TBD substitutions of Com2 (Zhang *et al*.^15^) and the wild-type CTD. (c) Graphical explanation of the mutations in the *M. barkeri* and *M. mazei* variants. The N-terminal domain (NTD) is highlighted in blue, and the C-terminal domain (CTD) is highlighted in orange, with the tRNA displayed in yellow. Individual mutations are colored according to their functional contribution, irrespective of domain: blue indicates mutations associated with improved tRNA binding, and orange indicates mutations associated with ncAA recognition.

**Figure 5.**
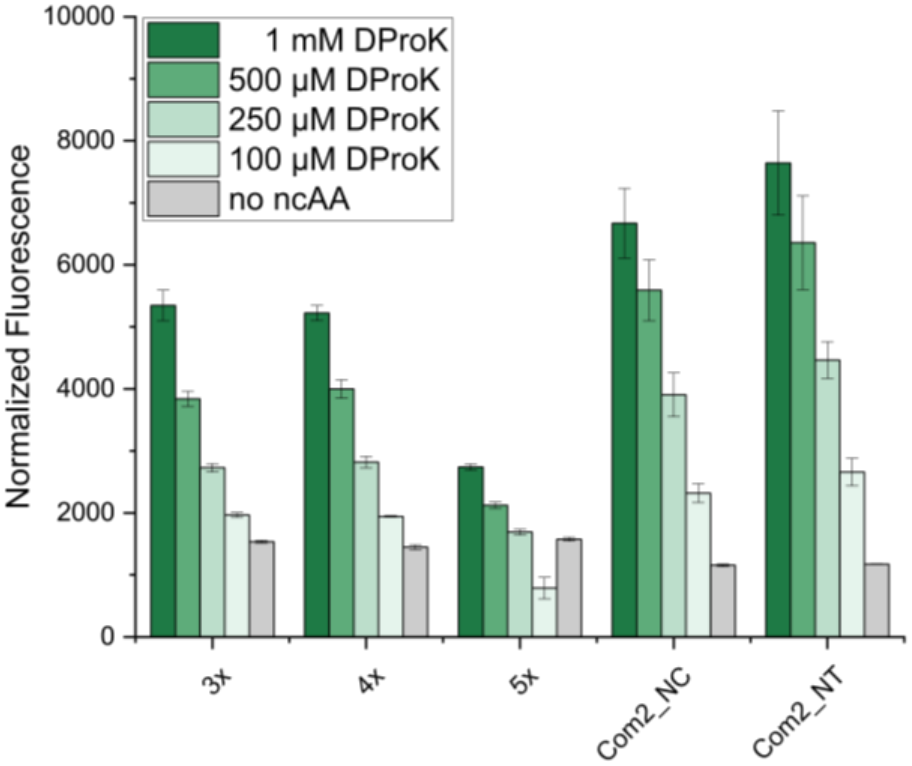
Fluorescence-based comparison of variants for DProK incorporation at levels of 100 µM to 1 mM. The *M. barkeri* variants 3x, 4x, and 5x are compared with the *M. mazei* derived variants Com2_NC and Com2_NT. Data represent the mean of biological triplicates from a single experiment; error bars indicate standard deviation. The gray bars show the no-ncAA control of each variant. Absolute values are specific to this experiment.

Given that Com2_NT appeared to be saturated, meaning that only minor differences in normalized fluorescence between 1 mM and 5 mM DProK were detectable (**Figure 4a**), the incorporation efficiency was further assessed at reduced ncAA concentrations of 500 µM, 250 µM, and 100 µM (**Figure 5**). At 500 µM, the normalized fluorescence of both Com2_NC and Com2_NT remained comparable to values observed at 1 mM, while the 3× control already showed an approximately 25% reduction in normalized fluorescence relative to the 1 mM condition. Com2_NT at 250 µM showed normalized fluorescence still more than two-fold over the negative control, but approximately 0.6-fold compared with the 500 µM condition after background correction, indicating lower sfGFP expression. Lowering the DProK concentration to 100 µM decreased the normalized fluorescence for Com2_NC and Com2_NT as well to only two-fold over the negative control. Overall, these results demonstrate that Com2_NT retains robust amber suppression in the sfGFP reporter assay at DProK concentrations as low as 500 µM. This represents a clear improvement over the 3× baseline, highlighting the practical potential of this variant for DProK incorporation under low-substrate condition.

TOYE was selected as a model scaffold based on a previous scaffold-screening study identifying position 67 as a promising site for DProK-based iminium catalysis, owing to its high conversion, favorable enantioselectivity, and thermostability.^1^ To validate the improved incorporation efficiency of the lead variants in this relevant protein scaffold, DProK and LProK were incorporated into TOYE at this position (TOYE_I67TAG) using Com2_NT and Com2_DT as the respective best-performing variants for each ncAA (Figure 4). A substrate concentration of 1 mM was used, matching the concentration employed in the previous study^7^ using the 3x variant. Protein concentrations were determined by bicinchoninic acid (BCA) assay and confirmed by sodium dodecyl sulfate polyacrylamide gel electrophoresis (SDS-PAGE), and the mass of the purified product was measured by liquid chromatography-mass spectrometry time-of-flight analysis (LC-MS TOF). The intact-protein mass is consistent with full-length TOYE carrying one ProK residue; all supporting data are provided in the appendix (**Figures S11–S15**). Com2_NT yielded 36 mg L^−1^ of TOYE_I67DProK, compared with 11 mg L^−1^ obtained with the 3x control, while Com2_DT yielded 19 mg L^−1^ of TOYE_I67LProK, compared with 9 mg L^−1^ for the 3x control, with all experiments performed in biological triplicates (**Figure 6**). These results correspond to approximately threefold and twofold increases in protein yield for DProK and LProK incorporation, respectively, over the 3x baseline, indicating that the engineering efforts described here improve incorporation at this substrate concentration (1 mM). A direct comparison with literature yields was not possible, as protein yields for DProK and LProK incorporation have, to our knowledge, not been reported in previous studies. Overall, the higher normalized fluorescence observed in the screening assay was accompanied by higher yields of purified protein in a relevant biocatalytic scaffold at 1 mM ncAA, establishing Com2_NT and Com2_DT as effective expression systems for DProK and LProK incorporation, respectively.

**Figure 6:**
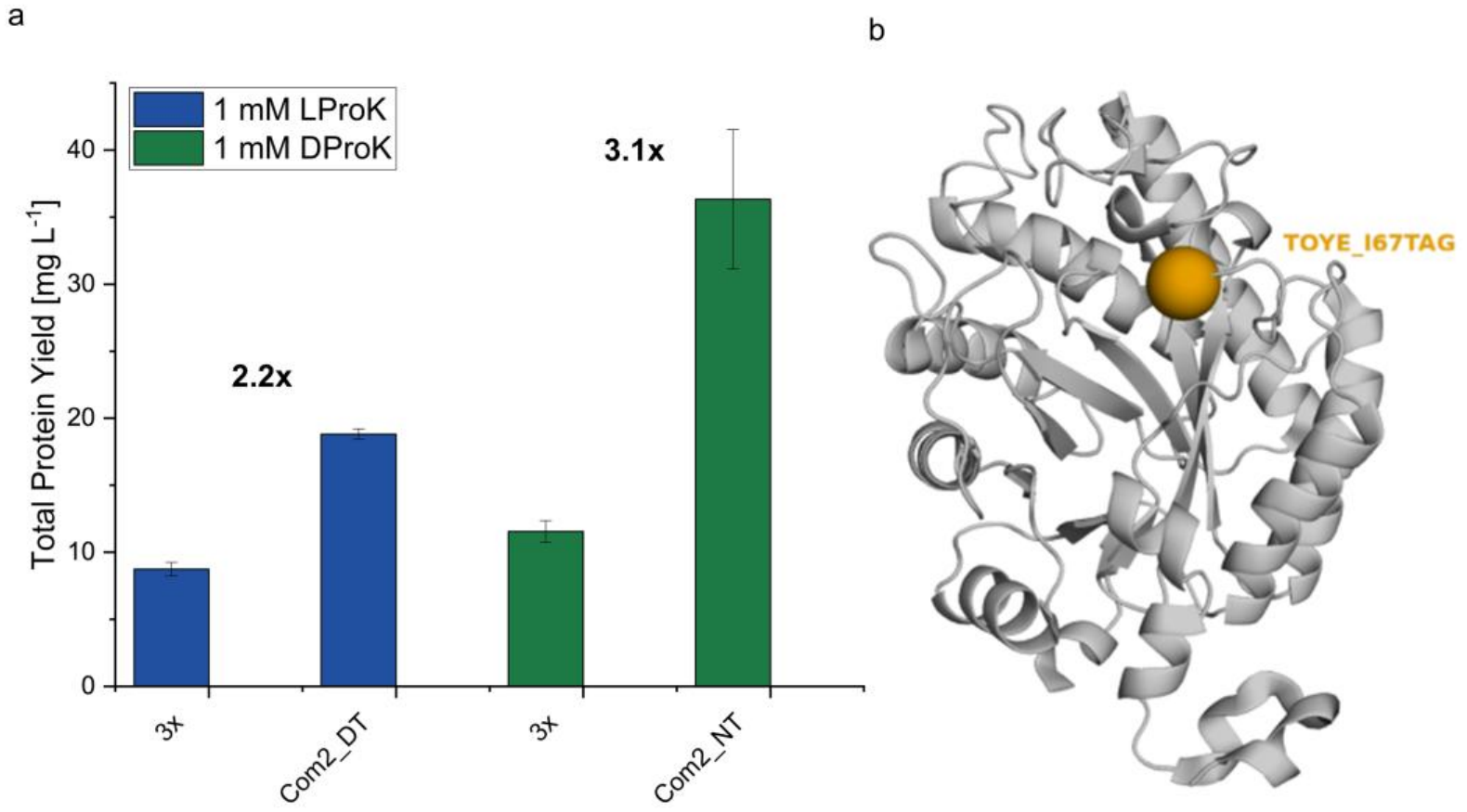
**(a)** Total protein yields of DProK- and LProK-containing TOYE_I67 obtained with engineered PylRS variants at 1 mM ncAA concentration. Yields of full-length TOYE harboring DProK (Com2_NT) or LProK (Com2_DT) at position 67 were determined by BCA assay and confirmed by LC-MS TOF. The difference between the variants is shown as the fold change between the bars. The 3x variant, whose design was adapted from a previously published incorporation system, was included as a comparator; as protein yields for this system have not been reported in the literature, the corresponding yields were determined here under identical conditions. Data represent the mean of biological triplicates; error bars indicate standard deviation. (**b**) PyMol representation of TOYE_I67TAG (PDB: 3KRU, chain A). The backbone is displayed in gray and position 67 in orange.

## Conclusions

By engineering both the tRNA-binding and the catalytic domain of PylRS, we developed variants capable of efficiently incorporating DProK and LProK at substrate concentrations as low as 1 mM, an order of magnitude below previous reporting of our group, with reporter expression for DProK remaining robust down to 500 µM. Initial CTD engineering identified the C313T substitution as beneficial for LProK and DProK incorporation. Building on this result, position N311 was selected for targeted screening, as it has been recurrently identified as a mutational hotspot in the PylRS engineering literature. This yielded the N311D substitution, which further increased ncAA-dependent reporter expression for LProK. To test whether tRNA-binding-domain engineering would further enhance activity, these CTD mutations were combined with an eleven-mutation TBD framework recently reported for *Mm*PylRS. Screening of the resulting variants by a fluorescence-based assay identified Com2_DT, carrying the N346D and C348T substitutions alongside the eleven TBD mutations, as the top-performing variant for LProK incorporation, and Com2_NT, carrying the C348T substitution alongside the same eleven TBD mutations, as the top-performing variant for DProK incorporation. Molecular docking provided a qualitative structural rationale for the distinct binding geometries adopted by LProK and DProK within the engineered active site, consistent with their differing CTD mutation requirements. These improvements translated into substantially increased protein yields upon incorporation into the model enzyme TOYE, exceeding those obtained with the previously established 3x variant by up to threefold. Together, these findings establish a foundation for the cost-effective production of artificial enzymes bearing secondary amine ncAAs for asymmetric aminocatalysis.

## Material and Methods

### Gibson Homology Cloning

The pEVOL vector harbors two copies of the aaRS gene: one under the control of the constitutive P*glnS* promoter, and one under the control of the inducible P_*araBAD*_ promoter. The constitutively expressed P_*glnS*_-driven copy was removed prior to mutagenesis to ensure that site-directed mutagenesis would act exclusively on the remaining P_*araBAD*_-driven, inducible copy, resulting in the pEVOL_1c vector. Deletion was achieved by Gibson Assembly-based excision, using back-to-back primers designed outward from the flanks of the target gene toward the backbone, with the forward primer carrying a 20 bp 5′ extension complementary to the reverse primer (primer sequences see **Table S2**).

The thermocycling conditions were as follows: an initial denaturation step at 95 °C for 30 seconds, followed by 30 cycles of denaturation at 95 °C for 10 seconds, annealing at 55–72 °C for 30 seconds (temperature dependent on the primer used) and extension at 72 °C for 25 seconds per kb; this was followed by a final extension step at 72 °C for 10 minutes. The product was confirmed by agarose gel electrophoresis (1% w/v) and purified using the QIAquick Gel Extraction Kit (Qiagen, Hilden, Germany). The purified linear product was treated with *Dpn*I (New England Biolabs, Ipswich, MA, USA) at 37 °C, overnight to remove residual parental plasmid, after which the sample was subjected to Gibson Assembly using a commercial Gibson Assembly Master Mix (New England Biolabs, Ipswich, MA, USA) and incubated at 50 °C for 60 min. The reaction was transformed into chemically competent *E. coli* DH5α cells (New England Biolabs, Ipswich, MA, USA), and successful deletion of the constitutive PylRS copy was confirmed by whole plasmid sequencing (Eurofins, Cologne, Germany).

### Cloning of pEVOL_1c_Com2_DT

Synthetic gene fragments encoding Com2_N346D_C348T and Com2_MbAdapt were ordered as linear dsDNA from Twist Bioscience (South San Francisco, CA, USA). The Com2 sequence was derived from Zhang *et al*.,^15^ and the N346D and C348T mutations were incorporated directly during ordering to generate Com2_DT. Com2_MbAdapt represents an adaptation of the Com2 TBD mutations to the *Methanosarcina barkeri* PylRS framework. It combines the engineered TBD of Com2 with CTD mutations optimized for the target ncAAs. Both constructs were designed to combine the activity-enhancing TBD engineering reported in the Com2 article^15^ with the previously identified CTD mutations. All constructs used in this study are listed in **Table S8**, and the DNA sequence of Com2_DT is given in **Table S6**.

The pEVOL_1c_*Mb*PylRS_4x plasmid was used as the vector backbone for all Gibson assembly cloning. The backbone and insert fragments were amplified by PCR using the same conditions as for site-directed mutagenesis (see above). Primers were designed to remove the Twist production adapters from the synthetic fragments and introduce homology overhangs of approximately 15 bp for Gibson Assembly at both fragment termini (see **Table S2**). Successful amplification of the backbone (approximately 4,300 bp) and the insert (approximately 1,300 bp) was confirmed by agarose gel electrophoresis (1% w/v). The fragments were then purified using the QIAquick Gel Extraction Kit (Qiagen), as described below.

Gibson Assembly was performed using an in-house-prepared Gibson Assembly Master Mix (see **Table S3-5** for composition) as previously described,^23^ when the commercial version was unavailable. Reactions were assembled on ice with 50 ng of vector backbone and a threefold molar excess of insert fragment, up to a total volume of 20 µL with sterile Milli-Q. The reactions were then incubated at 50 °C for 60 minutes in a Thermocycler. 3 µL of the assembly reaction were used to transform in-house prepared RbCl-competent *E. coli* NEB 10-beta or NEB 5-alpha cells (New England Biolabs, Ipswich, MA, USA) by heat shock. The cells were then allowed to recover for 1 hour at 37 °C in SOC medium (MP Biomedicals, Irvine, CA, USA) prior to plating on lysogeny broth (LB) agar supplemented with 35 µg mL^-1^ chloramphenicol. Correct assembly was confirmed by Sanger sequencing (Macrogen Europe, Amsterdam, the Netherlands).

### Generation of PylRS Variant Libraries by Site-Directed Mutagenesis

PylRS variants were generated by site-directed mutagenesis, following the Q5 Site-Directed Mutagenesis protocol (New England Biolabs, Ipswich, MA, USA). Back-to-back primers were designed with the forward primer containing the desired point mutation(s), following the manufacturer’s guidelines (see **Table S1**). PCR amplification was performed in a 50 µL reaction containing Phusion Hot Start Flex 2× Master Mix (New England Biolabs, Ipswich, MA, USA), 0.5 µM of each primer, 3% (v/v) DMSO and less than 250 ng of the pEVOL_1c_4x template plasmid. The thermocycling conditions were as described above. Successful amplification was confirmed by agarose gel electrophoresis (1% w/v). The PCR product was then excised and purified using a QIAquick Gel Extraction Kit (Qiagen), following the manufacturer’s instructions.

The purified linear PCR products were circularized using a KLD (kinase-ligase-*Dpn*I) treatment adapted from DeMott *et al*.^24^ The KLD enzyme mix was prepared in-house according to the formulation described in the aforementioned protocol. Unlike the standard protocol, which uses unpurified PCR product directly, gel-purified product was used as the starting material to improve reaction efficiency. Reactions were prepared using 1 µL of gel-purified PCR product, 8.5 µL of in-house KLD Master Mix and 0.5 µL of in-house KLD Enzyme Mix in a total volume of 10 µL. For the incubation, a two-step process in the Thermocycler was used: 10 minutes at 22 °C, followed by 20 minutes at 37 °C. After this, the reactions were held at 4 °C. This treatment simultaneously phosphorylates the linear PCR product via T4 polynucleotide kinase, ligates the blunt ends via T4 DNA ligase, and degrades the methylated template plasmid via *Dpn*I endonuclease.

### Fluorescence Intensity based Amber Stop Codon Suppression assay

The pEVOL_1c_*Mb*PylRS variant plasmids were freshly transformed into chemically competent *E. coli* BL21(DE3) cells harboring a pET28a vector encoding an sfGFP_150TAG reporter construct. Transformants were selected on LB agar supplemented with chloramphenicol (35 µg mL^−1^) and kanamycin (50 µg mL^−1^). Precultures were grown overnight at 37 °C in LB medium containing the same antibiotic concentrations.

The efficiency of amber suppression was assessed using a fluorescence-based incorporation assay in 96-deep-well plates. The ncAAs LProK and DProK (Melius, Tarragona, Spain) were tested at concentrations ranging from 100 µM to 5 mM. Main cultures were prepared by adding an LB medium supplemented with 35 µg/mL chloramphenicol, 50 µg/mL kanamycin and 5 mM nicotinamide (included as a CobB deacylase inhibitor) directly into each well of the deep-well plate. Each well contained 480 µL of medium and was inoculated with 10 µL from the corresponding preculture. Each variant was tested in biological triplicate: three colonies were picked independently from the transformation plate, grown as separate precultures, and inoculated into three separate wells of the same deep-well plate. The plate layout included a negative control (IPTG and Arabinose in LB without ncAA) to account for background read-through to confirm suppression activity. The cultures were incubated at 37 °C with orbital shaking at 850 rpm on a light duty orbital shaker (OHAUS, Parsippany, NJ, USA). Induction of sfGFP expression and OTS via IPTG (1mM) and arabinose (0.2%), respectively, was initiated after 3 h, when the OD_600_ reached approximately 0.6-0.8, by adding 10 µL to a total volume of 500 µL. Following induction, the plates were transferred to 30 °C and incubated for approximately 20 h.

For measurement, 100 µL of the culture from each well was transferred to UV-transparent 96-well microplates (UV-STAR^®^, COC, F-bottom; Greiner Bio-One, Kremsmünster, Austria). A_600_ and sfGFP fluorescence intensity were measured using a Tecan Spark 20M multimode microplate reader (Tecan, Männedorf, Switzerland). Absorbance was recorded at 600 nm (10 flashes, settling time 300 ms). Fluorescence was measured with an excitation wavelength of 480 nm and an emission wavelength of 530 nm (with a bandwidth of 20 nm for both). Each well was read in technical triplicate, and these readings were averaged before combining the three biological replicates. The detector gain was held at 40% gain throughout a plate. Fluorescence values were normalized to OD_600_ to account for differences in cell density between wells.

### Data analysis and presentation

Normalized fluorescence was calculated for each well as the sfGFP fluorescence intensity divided by A_600_. Each figure panel shows the mean and standard deviation of three biological replicates measured on a single assay plate in one session. Absolute normalized fluorescence values differ between independent experiments for the same construct and ncAA concentration. Possible contributions include differences in culture state at induction and independently prepared ncAA stock solutions. Variants are therefore compared only within an experiment, and absolute values are not compared between figures. Fold changes and ratios between variants were calculated from background-corrected values: the mean normalized fluorescence of the no-ncAA control of the same variant in the same experiment was subtracted from the mean of the ncAA-supplemented cultures, and the standard deviations of sample and control were combined as the square root of the sum of their squares. Ratios of the same variant pairs from independent experiments are given in **Table S7**. Differences between two variants within one experiment were tested with a two-sided Welch’s t-test^22^ on the background-corrected means and the combined standard deviations (n = 3 biological replicates per variant; Welch–Satterthwaite degrees of freedom). The p-values reflect the variation between replicates on one plate only.

### Expression and Purification of Model Protein

*E. coli* BL21(DE3) cells co-transformed with pEVOL_1c_*Mb*PylRS plasmid variants and a pET28a vector encoding TOYE_I67TAG with a C-terminal His-tag were used for ncAA incorporation experiments. The following PylRS variants were evaluated: pEVOL_1c_3x (reference variant), pEVOL_1c_Com2DT (for LProK incorporation), and pEVOL_1c_Com2_NT (for DProK incorporation). Transformants were selected on LB agar supplemented with chloramphenicol (35 µg mL^−1^) and kanamycin (50 µg mL^−1^). Precultures of 5 mL LB medium supplemented with the same antibiotics were inoculated from single colonies and grown overnight at 37 °C with orbital shaking at 135 rpm.

Main cultures of 50 mL LB medium supplemented with chloramphenicol (35 µg mL^−1^), kanamycin (50 µg mL^−1^), nicotinamide (5 mM), and the respective ncAA (LProK or DProK, 100 µM–5 mM) were inoculated from precultures and incubated at 37 °C, 135 rpm. Upon reaching an OD_600_ of approximately 0.6, expression was induced by the addition of IPTG to a final concentration of 1 mM and L-Arabinose to 0.2%. Following induction, cultures were transferred to 28 °C and incubated overnight at 135 rpm. All expressions were performed in biological triplicates.

Cells were harvested by centrifugation at 8,000 × *g*, 4 °C for 30 min (Eppendorf, Hamburg, Germany). Cell pellets were resuspended in lysis buffer (50 mM Tris-HCl, 10 mM imidazole, 100 mM NaCl, 10% (v/v) glycerol, pH 8.0) supplemented with freshly added PMSF (0.1 mM) and a spatula tip of DNase I, and lysed by sonication on ice (5 s on, 7 s off, amplitude 70%, 5 min total; Fisherbrand 120 sonicator using a 6.3mm tip). Cell debris was removed by centrifugation at 15000 rpm, 4 °C for 30 min, and the clarified lysate was applied onto a Ni Sepharose™ Fast Flow histidine tagged protein purification resin (Cytiva, Uppsala, Sweden) gravity flow column equilibrated with 10 column volumes (CV) of wash buffer (50 mM Tris-HCl, 20 mM imidazole, 100 mM NaCl, 10% (v/v) glycerol, pH 8.0). The column was washed with 5 CV of wash buffer, and bound protein was eluted with 4 CV of elution buffer (50 mM Tris-HCl, 250 mM imidazole, 100 mM NaCl, 10% (v/v) glycerol, pH 8.0). Purification fractions were analyzed by SDS-PAGE on 4–20% Bis-Tris ExpressPlus gels (GenScript, Piscataway, NJ, USA) according to Laemmli,^25^ using InstantBlue Coomassie staining (Abcam, Cambridge, UK) for visualization. Total protein yield was quantified via the Pierce™ BCA Protein Assay Kit (Thermo Fisher Scientific, Waltham, MA, USA) and the masses checked via LCMS TOF 6200 series (Agilent, Santa Clara, CA, USA). Purified protein fractions were flash-frozen in liquid nitrogen and stored at -20 °C.

### Molecular Docking of LProK and DProK into *Mm*PylRS

Molecular docking was performed using MOE 2024.06 (Chemical Computing Group, Montreal, Canada). The crystal structure of *M. mazei* PylRS in complex with pyrrolysyl-AMP (PDB: 2Q7H) was used as the docking receptor. The structure was protonated under physiological conditions (pH 7.4, T = 310.15 K) using the Protonate 3D function and subsequently prepared using the QuickPrep function with protonation, refinement, and tether settings disabled. The native co-crystallized ligand was retained in the binding site during receptor preparation and removed prior to docking.

To model the binding pockets of the CTD mutation combinations identified in this study, two mutant receptor structures were generated by mutating the prepared receptor in PyMol: an N346D/C348T double mutant, corresponding to the CTD mutations of the 5x variant and used for LProK docking, and a C348T single mutant, corresponding to the CTD mutations of the 4x variant and used for DProK docking, with N346 retained as the wild-type asparagine. Each mutated structure was then re-processed in MOE using the QuickPrep function prior to docking.

Three-dimensional structures of LProK, DProK, and pyrrolysine were generated from canonical SMILES codes drawn in ChemDraw 22.2 (PerkinElmer, Waltham, MA, USA). The ligands were imported into MOE, washed to remove counter-ions, and protonated at pH 7.4 using the dominant protonation state function; the protonation state of the amine backbone was manually adjusted to the reactive NH_2_ form. Ligand energies were subsequently minimized with chirality preserved.

Docking was carried out using the Triangle Matcher placement method with a rigid receptor. The London dG scoring function was used to score 1000 generated placements, from which the top 60 were selected for refinement. Refined poses were rescored using the GBVI/WSA dG scoring function and were retained for analysis. For each ligand, the highest-scoring pose showing consistent alignment of the pyrrolidine ring and the reactive amine group with the expected orientation of the native substrate was selected for analysis. To validate the docking protocol, free pyrrolysine was redocked into the unmutated receptor, and the top-ranked pose was compared, by visual superposition, with the pyrrolysyl moiety of the crystallographic ligand pyrrolysyl-AMP.

### Use of LLMs for text polishing

During the preparation of this manuscript, the authors used Sonnet 4.6 and 5.0 (Anthropic, San Francisco, CA, USA) and DeepL Write (DeepL SE, Cologne, Germany) to edit the text for grammar, phrasing, and readability. These tools were not used to generate original scientific concepts, interpret data, or draft new content. After the automated text polishing process, the authors critically reviewed, revised, and edited all outputs and take full responsibility for the accuracy, integrity, and veracity of the final text.

## Author contributions

**JH Illies**: Conceptualization (lead), Data Curation, Investigation (lead), Formal Analysis, Visualization, Writing – Original Draft Preparation, Writing – Review & Editing; **A Gran-Scheuch**: Conceptualization (supporting) and Investigation (supporting); **I Drienovská**: Conceptualization, Funding Acquisition, Resources, Supervision, Writing – Review & Editing.

## Data availability

The relevant data of the manuscript is either supplied in text or in the Supporting information. Sequences and substitutions of all constructs are given in Tables S6 and S8.

## Acknowledgements

The authors thank Bas de Boer and Iwan de Esch for discussing the docking data and support with the facilities for the docking calculations, respectively. The authors would like to thank Bart Brouwer for his diligent proofreading of the manuscript. This work was supported by the EU’s Horizon Europe research and innovation program (Marie Skłodowska-Curie grant agreement No. 101072686).

