## Supporting information for "Combining tRNA-binding and Active-site Engineering Improves Incorporation of Secondary Amine Noncanonical Amino Acids"

**Table S1**: Site-directed mutagenesis primers. Primers were designed back-to-back (non-overlapping) for site-directed mutagenesis. The forward primer always carries the mutation(s), and the reverse primer was chosen to match its melting temperature. Each reverse primer name lists the forward primers it was used with.

| Primer Name | Sequence |
| --- | --- |
| 1xMbPylRS4x_N311D_forw. | CACCATGGTTGATTTTACCCAAATG |
| 1xMbPylRS4x_N311F_forw. | CACCATGGTTTTTTTTACCCAAATGG |
| 1xMbPylRS4x_N311K_forw. | CACCATGGTTAAATTTACCCAAATG |
| 1xMbPylRS4x_N311S/K_rev. | AATTCTTCCAGGTGTTCTTTG |
| 1xMbPylRS4x_N311L_forw. | CACCATGGTTCTGTTTACCCAAATGGG |
| 1xMbPylRS4x_N311M_forw. | CACCATGGTTATGTTTACCCAAATGGG |
| 1xMbPylRS4x_N311S_forw. | CACCATGGTTAGCTTTACCCAAATG |
| 1xMbPylRS4x_N311A_forw. | CACCATGGTTGCGTTTACCCAAATGGG |
| 1xMbPylRS4xN311A/D/F/L/M/W_rev. | AATTCTTCCAGGTGTTC |
| 1xMbPylRS_4x_N311NNK_forw. (N311V) | NNKTTTACCCAAATGGGCAGCGGCTGC |
| 1xMbPylRS_4x_N311NNK_rev. (N311V) | TTTGGGTAAAMNNAACCATGGTGAATTCTTCCAGG |
| 1xMbPylRS4x_N311W_forw. | CACCATGGTTTGGTTTACCCAAATGGG |
| 1xMbPylRS4x_N311D_313Y_forw. | GGTTGATTTTTATCAAATGGGCAGC |
| 1xMbPylRS4x_N311D_313V_forw. | GGTTGATTTTGTGCAAATGGGCAGC |
| 1xMbPylRS4x_N311D_313I_forw. | GGTTGATTTTATTCAAATGGGCAGCG |
| 1xMbPylRS4x_N311D_313F_forw. | GGTTGATTTTTTTCAAATGGGCAGC |
| 1xMbPylRS4x_N311D_313G_forw. | GGTTGATTTTGGCCAAATGGGCAG |
| 1xMbPylRS4x_N311D_313W_forw. | GGTTGATTTTTGGCAAATGGGCAGC |
| 1xMbPylRS4x_N311D_313E_forw. | GGTTGATTTTGAACAAATGGGCAGC |
| 1xMbPylRS4x_N311D_313S_forw. | GGTTGATTTTAGCCAAATGGGCA |
| 1xMbPylRS4x_N311D_313A_forw. | GGTTGATTTTGCGCAAATGGGCAG |
| 1xMbPylRS4x_N311D_313C_forw. | GGTTGATTTTTGCCAAATGGGCAG |
| 1xMbPylRS4x_N311D_313/A/C/E/F/G/I/L/S/V/W/Y_rev. | ATGGTGAATTCTTCCAGG |
| 1xMbPylRS4x_T313C_forw. (3x) | GGTTAACTTTTGCCAAATGGGCAG |
| Mm_tRNA_fw. | CCCGCATTGGAAACCTGATCATG |
| Mm_tRNA_rev. | GCGCATCTTACTGCGCAG |

**Table S2**: Gibson Homology Cloning Primers.

| Primer Name | Sequence |
| --- | --- |
| 1xMbPylRS4x_ML_fwd. | AATTAGATCCATGAACAAAAAACCGCTG |
| 1xMbPylRS4x_ML_rev. | GTCGACTTATTTACAGGTTCGTGCTAATG |
| 1xMbPylRS_BB_fwd. | GAACCTGTAAATAAGTCGACCATCATCATC |
| 1xMbPylRS_BB_rev. | TTTTGTTCATGGATCTAATTCCTCCTGTTAG |
| pEVOL2xto1x_fwd. | GCTTTGAGGAATCCCATATGATGGCTGCAGTTTCAAACGCTAAATTGC |
| pEVOL2xto1x_rev. | CCATCATATGGGATTCCTCAAAG |

**Table S3**: Gibson Assembly Composition.

| Component | Volume |
| --- | --- |
| Gibson Assembly Master Mix (in-house) | 15 µL |
| Vector backbone | 50 ng |
| Insert | 150 ng |
| Sterile Milli-Q | to 20 µL |

**Table S4**: Composition of Gibson Assembly Master Mix.

| **Component** | **Volume** |
| --- | --- |
| 5× ISO Reaction Buffer (in-house, see Supplementary Table S5) | 320 µL |
| T5 Exonuclease,10 U/µL (New England Biolabs) | 0.64 µL |
| Q5 Polymerase (New England Biolabs, M0491L) | 20 µL |
| Taq DNA ligase, 40 U/µL (New England Biolabs M0208L) | 160 µL |
| Sterile Milli-Q | 699 µL |

**Table S5**: Composition of 5× Isothermal (ISO) Reaction Buffer.

| **Component** | **Stock Solution** | **Volume/Amount** |
| --- | --- | --- |
| 25 % PEG-8000 (Merck) | / | 1.5 g |
| 500 mM Tris/HCl pH 7.5 | 1 M | 3000 µL |
| 50 mM $MgCl_2$ | 2 M | 150 µL |
| 50 mM DTT | 1 M | 300 µL |
| 1 mM dATP | 100 mM (Carl Roth) | 60 µL |
| 1 mM dCTP | 100 mM (Carl Roth) | 60 µL |
| 1 mM dGTP | 100 mM (Carl Roth) | 60 µL |
| 1 mM dTTP | 100 mM (Carl Roth) | 60 µL |
| 5 mM NAD | 100 mM (Carl Roth) | 300 µL |
| Milli-Q | / | to 6000 µL |

**Table S6**: Name and DNA sequence. The other constructs differ from the sequences in the main text by the substitutions listed in Table S8.

| Name | DNA Sequence |
| --- | --- |
| Com2_DT | ATGAATAAAAAGCCGCTGTATACCCTGATTTCGGCGACCGGGCTGTGGATGAGCCGTACGGGTACGATTCATAAAA<br>TTAAACACCACGAAATTTCGCGTAGCAAAATTTACATTGAAATGGCATGTGGCGATCATCTGGTTGTCAACAATAGT<br>CGTAGTAGCCGTCCGGCACGTGCACTGAAATACCTGAAATACCGCAATACATGTAAACGTTGTCGTTGGAGCGATG<br>AGGATCTGAATAAATTTCTGACCAAAGCAAATGAAGACCAAACCAGCGTTAAAGTGAAAGTTGTAAGCGCACCGA<br>CCCGCACCAAAAAGGCCATGCCGAAAAGCGTTGCTCGTGCACCGAAACCGCTGGAAAACAGCGAAGCAGCACA<br>GGCACAGCCGAGCGGCAGCAAATTTAGCCCGGCAATTCCAGTATCAACCCAAGAAAGCGTTAGCGTCCCAGCAAG<br>TGTAAGCACCAGCATCAGCAGCATTAGCACCGGTGCAACCGCAAGTGCACTGGTGAAAGGAAACACAAATCCTAT<br>TACCAGCATGTCCGCACCAGTACAGGCAAGCGCACCAGCACTGACCAAACGTCAAACCGATCGTCTGGAAGTTCT<br>GCTGAACCCGAAAGATGAAATCTCACTGAATAGCGGCAAACCGTTCCGTGAACTGGAAAGCGAACTGCTGAGCCG<br>TCGTAAAAAGGATCTGCAACAAATTTATGCCGAAGAGCGTGAAAACTACCTGGGGAAACTGGAACGTGAAATCAC<br>CCGTTTTTTCGTTGATCGTGGTTTTCTGGAAATTAAATCACCTATTCTGATCCCGCTGGAATATATTGAACGTATGGG<br>AATTGATAACGATACTGAGCTGAGCAAACAGATTTTTCGCGTTGATAAAAATTTCTGTCTGCGTCCGATGCTGGCAC<br>CGAATCTGTATAACTACCTGCGTAAACTGGATCGTGCGCTGCCGGATCCGATTAAAATTTTTGAGATTGGTCCGTGT<br>TACCGTAAAGAAAGCGACGGTAAAGAACATCTGGAAGAATTTACCATGCTGGATTTTACCCAAATGGGTAGCGGTT<br>GTACACGTGAAAATCTGGAAAGCATTATTACCGATTTCCTGAATCATCTGGGAATTGATTTTAAAATCGTCGGTGATA<br>GCTGCATGGTTTATGGTGATACTCTGGATGTGATGCATGGTGACCTGGAACTGAGCAGCGCAGTTGTTGGGCCGAT<br>TCCGCTGGACCGTGAATGGGGTATTGATAAACCGTGGATTGGTGCGGGTTTTGGTCTGGAACGCCTGCTGAAAGT<br>GAAACATGATTTTAAAAACATCAAACGCGCAGCACGTAGCGAGAGCTATTATAATGGAATTAGTACGAATCTGTAA |
| *Mm* PylT | GGAAACCTGATCATGTAGATCGAATGGACTCTAAATCCGTTCAGCCGGGTTAGATTCCCGGGGTTTCCGCCA |

**Table S7**: Reference values and ratios between variants in independent experiments (background-corrected).

| Experiment | Fig. 2 | Fig. 4 | Fig. 5 | Fig. S8 | Fig. S9 | Range |
| --- | --- | --- | --- | --- | --- | --- |
| **LProK, 5 mM** | | | | | | |
| 4x, background-corrected fluorescence | 610 | 5440 | / | 438 | 1508 | 438-5440 |
| 5x / 4x | 1.75 | 1.72 | / | 1.79 | 1.61 | / |
| Com2_DT / 4x | / | 2.92 | / | / | 4,10 | / |
| Com2_DT / 5x | / | 1.70 | / | / | 2.55 | / |
| **DProK, 1 mM** | | | | | | |
| 3x, background-corrected fluorescence | / | 6597 | 3807 | / | / | 3807-6597 |
| 4x / 3x | / | 0.95 | 0.99 | / | / | / |
| 5x / 3x | / | 0.29 | 0.31 | / | / | / |
| 5x / 4x | / | 0.30 | 0.31 | / | / | / |
| Com2_NC / 3x | / | 1.34 | 1.45 | / | / | / |
| Com2_NT / 3x | / | 1.70 | 1.70 | / | / | / |
| Com2_NT / Com2_NC | / | 1.27 | 1.17 | / | / | / |
| **DProK, 5 mM** | | | | | | |
| 4x, background-corrected fluorescence | 2617 | 9589 | / | / | / | 2617-9589 |
| 5x / 4x | 0.11 | 0.71 | / | / | / | / |

Values are based on the mean normalized fluorescence (FI/OD600) of biological triplicates, corrected for background by subtracting the mean of the no-ncAA control of the same variant measured in the same experiment. Each experiment (figure) was performed on a single plate, and ratios were calculated within an experiment from the corrected means. A dash indicates that the quantity was not measured in that experiment. Only conditions measured in more than one experiment are shown. Range gives the minimum and maximum across experiments. For LProK, 4x was used as the reference because the corrected signal of 3x is close to its no-ncAA control, which makes ratios to 3x imprecise. In Fig. 2, 5x denotes 4x_N311D. Comparisons measured in a single experiment only are not listed.

**Table S8**: Constructs used in this study.

| Variant | PylRS origin | tRNA-binding-domain (TBD) substitutions | Active-site (CTD) substitutions | tRNA |
| --- | --- | --- | --- | --- |
| 3x | *M. barkeri* | R61K, H63Y, S158R | / | *Mb* PylT |
| 4x | *M. barkeri* | R61K, H63Y, S158R | C313T | *Mb* PylT |
| 5x | *M. barkeri* | R61K, H63Y, S158R | N311D, C313T | *Mb* PylT |
| Com2_MbAdapt | *M. barkeri* | D2N, D7Y, V31I, T56P, R61K, H62Y, H63L, K67N, V74W | N311D, C313T | *Mb* PylT |
| Com2_NC | *M. mazei* | D2N, N7Y, V31I, T56P, R61K, H62Y, H63L, K67N, V74W, T122S, S193R | / | *Mm* PylT |
| Com2_NT | *M. mazei* | D2N, N7Y, V31I, T56P, R61K, H62Y, H63L, K67N, V74W, T122S, S193R | C348T | *Mm* PylT |
| Com2_DT | *M. mazei* | D2N, N7Y, V31I, T56P, R61K, H62Y, H63L, K67N, V74W, T122S, S193R | N346D, C348T | *Mm* PylT |

Mb: *M. barkeri* numbering; Mm: *M. mazei* numbering. Positions in the N-terminal domain carry the same numbers in both enzymes, and the active-site residues N311 and C313 of *M. barkeri* correspond to N346 and C348 of *M. mazei*. 3x, 4x and 5x carry H63Y, whereas the Com2 framework carries H62Y and H63L. Com2_MbAdapt was initially evaluated with the native *M. barkeri* tRNA (Fig. S9). Position 7 is Asp in MbPylRS, so N7Y of MmPylRS corresponds to D7Y. T122S is already present in MbPylRS (Ser121), and S193R (Ser158 in MbPylRS) was not introduced; Com2_MbAdapt therefore carries nine of the eleven Com2 substitutions. Com2_NC is the Com2 variant of Zhang et al. (ref. 15, Com2-WT) with the wild-type C-terminal domain. PylT: tRNAPyl.

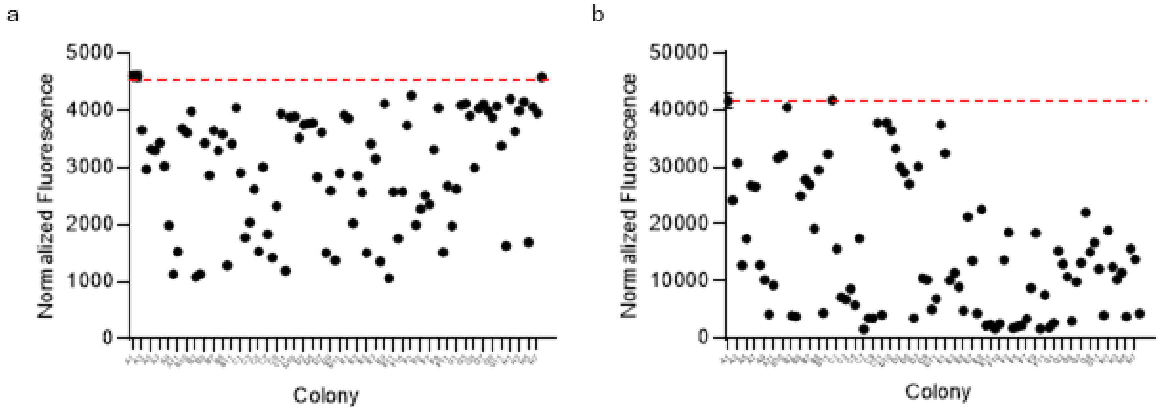


**Figure S1**: Normalized fluorescence (FI A600-1) of 4x NNK library variants on the D4 backbone targeting position L270, screened for LProK (**a**) and DProK (**b**) incorporation. An NNK library was constructed at position L270 in the D4_4x (R61K, H63Y, S193R, C313T) and expressed in *E. coli* BL21(DE3) harboring the OA12_*Mb*PylT_sfGFP150TAG reporter plasmid in the presence of 2 mM ncAA and 5 mM nicotinamide. Individual colonies are labeled according to their well position. The red line indicates the normalized fluorescence of the 4x control, with variants exceeding this threshold considered potential hits.

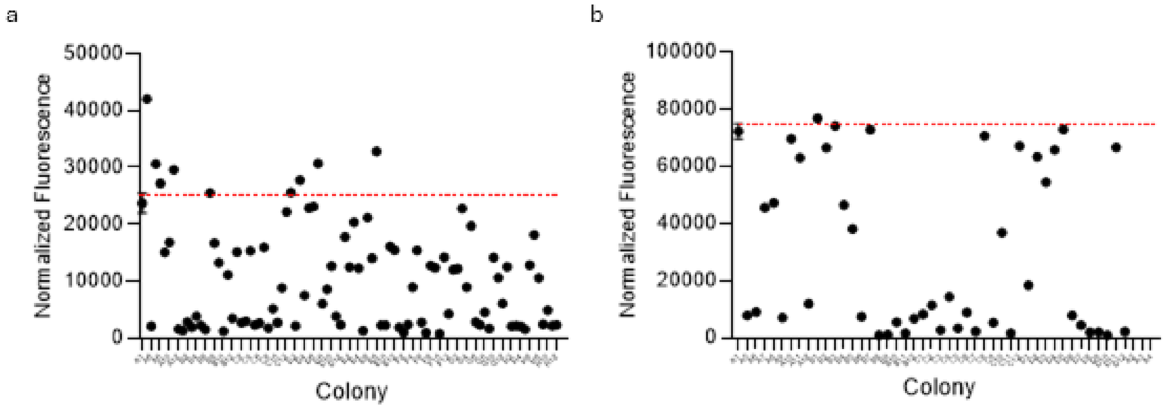


**Figure S2**: Normalized fluorescence (FI A600-1) of 4x NNK library variants on the D4 backbone targeting position A267, screened for LProK (**a**) and DProK (**b**) incorporation. An NNK library was constructed at position A267 in the D4_4x (R61K, H63Y, S193R, C313T) and expressed in *E. coli* BL21(DE3) harboring the OA12_*Mb*PylT_sfGFP150TAG reporter plasmid in the presence of 2 mM ncAA and 5 mM nicotinamide. Individual colonies are labeled according to their well position. The red line indicates the normalized fluorescence of the 4x control, with variants exceeding this threshold considered potential hits.

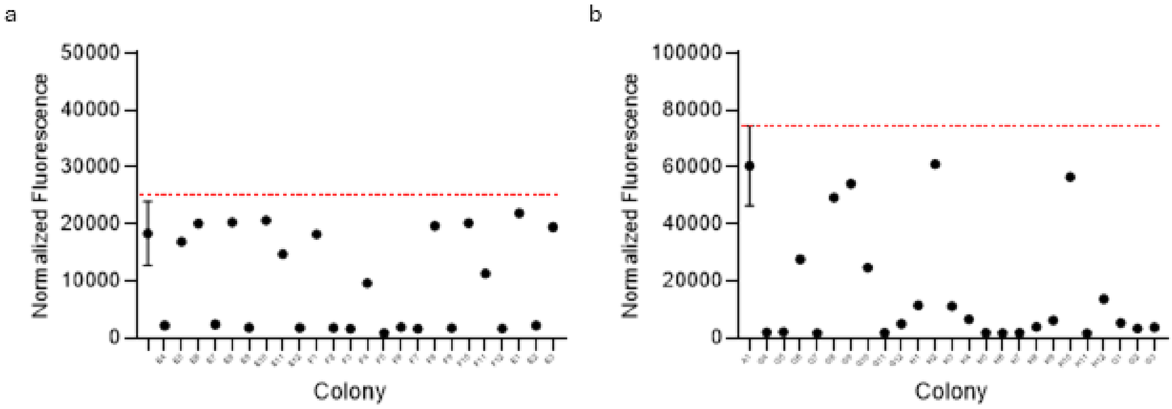


**Figure S3**: Normalized fluorescence (FI A600-1) of 4x NNK library variants on the D4 backbone targeting position Y271, screened for LProK (**a**) and DProK (**b**) incorporation. An NNK library was constructed at position Y271 in the D4_4x (R61K, H63Y, S193R, C313T) and expressed in *E. coli* BL21(DE3) harboring the OA12_*Mb*PylT_sfGFP150TAG reporter plasmid in the presence of 2 mM ncAA and 5 mM nicotinamide. Individual colonies are labeled according to their well position. The red line indicates the normalized fluorescence of the 4x control, with variants exceeding this threshold considered potential hits.

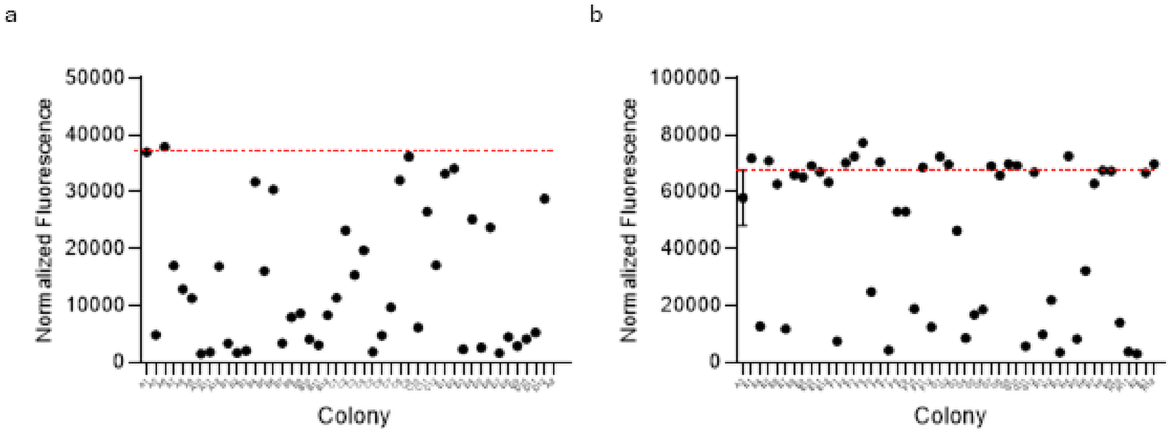


**Figure S4:** Normalized fluorescence (FI A600-1) of 4x NNK library variants on the D4 backbone targeting position L274, screened for LProK (**a**) and DProK (**b**) incorporation. An NNK library was constructed at position L274 in the D4_4x (R61K, H63Y, S193R, C313T) and expressed in *E. coli* BL21(DE3) harboring the OA12_*Mb*PylT_sfGFP150TAG reporter plasmid in the presence of 2 mM ncAA and 5 mM nicotinamide. Individual colonies are labeled according to their well position. The red line indicates the normalized fluorescence of the 4x control, with variants exceeding this threshold considered potential hits.

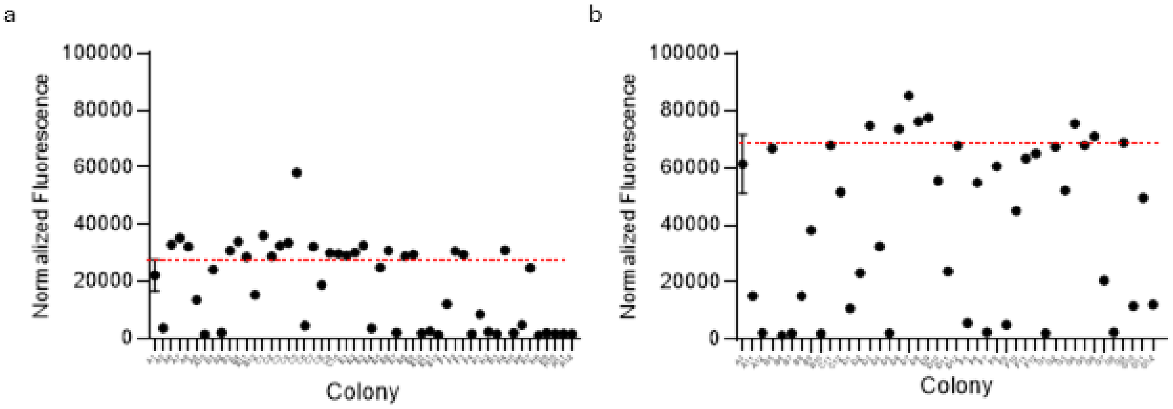


**Figure S5**: Normalized fluorescence (FI A600-1) of 4x NNK library variants on the D4 backbone targeting position W382, screened for LProK (**a**) and DProK (**b**) incorporation. An NNK library was constructed at position W382 in the D4_4x (R61K, H63Y, S193R, C313T) and expressed in *E. coli* BL21(DE3) harboring the OA12_*Mb*PylT_sfGFP150TAG reporter plasmid in the presence of 2 mM ncAA and 5 mM nicotinamide. Individual colonies are labeled according to their well position. The red line indicates the normalized fluorescence of the 4x control, with variants exceeding this threshold considered potential hits.

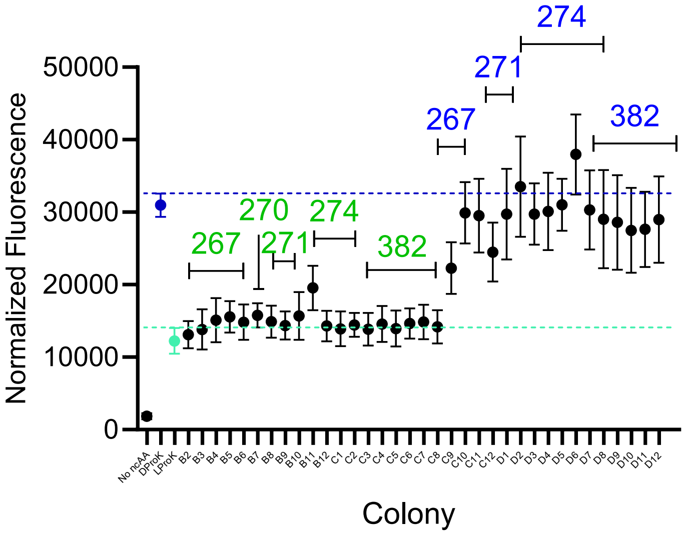


**Figure S6:** Normalized fluorescence (FI $A_{600}^{-1}$) of selected hits from NNK library screening of positions A267, L270, Y271, L274, and W382 in the D4_4x backbone (R61K, H63Y, S193R, C313T), retested for LProK and DProK incorporation**.** Variants were expressed in *E. coli* BL21(DE3) harboring the OA12_*Mb*PylT_sfGFP150TAG reporter plasmid in the presence of 2 mM ncAA and 5 mM nicotinamide. Individual colonies are labeled according to their well position. The red lines indicate the normalized fluorescence of the D4_4x control for DProK (dark blue) and LProK (green) incorporation, respectively. Data represent the mean of biological triplicates from a single experiment; error bars indicate standard deviation.

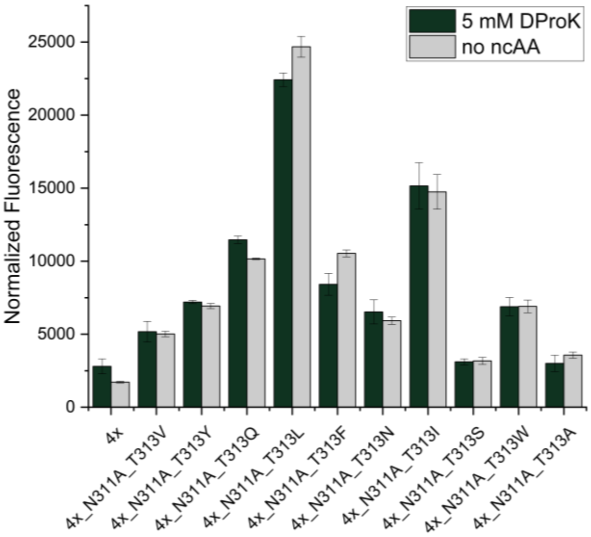


**Figure S7:** Normalized fluorescence (FI $A_{600}^{-1}$) of 4x_N311A_T313X variants screened for DProK incorporation at 5 mM ncAA, in an attempt to restore selectivity while maintaining the elevated incorporation activity of the N311A variant. Variants carrying the N311A substitution in the D4_4x backbone (R61K, H63Y, S193R, C313T) were additionally mutated at position T313 to V, Y, Q, L, F, N, I, S, W, A, and expressed in *E. coli* BL21(DE3) harboring the pET28a_sfGFP150TAG reporter plasmid in the presence of 5 mM DProK and 5 mM nicotinamide. A no-ncAA negative control was included for each variant to assess background amber read-through. Data represent the mean of biological triplicates from a single experiment; error bars indicate standard deviation.

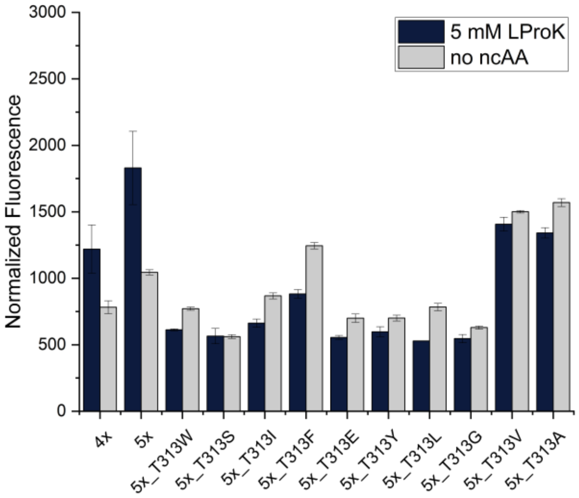


**Figure S8:** Normalized fluorescence (FI $A_{600}^{-1}$) of 5x_T313X variants screened for 5 mM LProK incorporation. Variants carrying the T313 substitutions W, S, I, F, Q, Y, L, G, V, and A were constructed in 5x backbone (R61K, H63Y, S193R, N311D, C313T) and expressed in *E. coli* BL21(DE3) harboring the pET28a_sfGFP150TAG reporter plasmid in the presence of 5 mM LProK and 5 mM nicotinamide. LProK-supplemented conditions are shown in blue and no-ncAA negative controls in gray. The 5x parent variant and 4x are included as controls. Data represent the mean of biological triplicates from a single experiment; error bars indicate standard deviation.

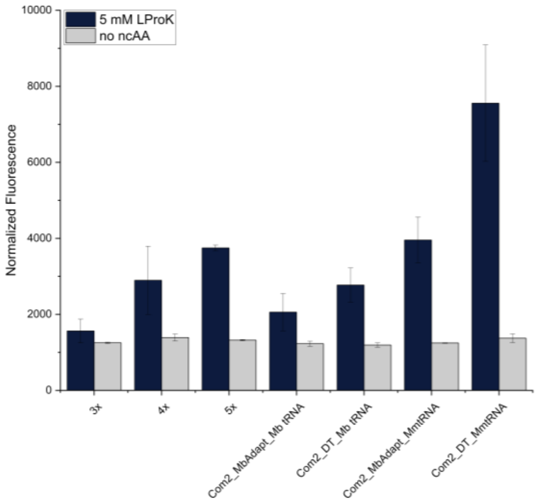


**Figure S9:** Normalized fluorescence (FI $A_{600}^{-1}$) of Com2-derived variants with *M. mazei* PylT compared to *M. barkeri* PylT at 5 mM LProK incorporation. Com2_MbAdapt and Com2_DT were initially evaluated in the pEVOL_1c backbone carrying the native *M. barkeri* PylT, and subsequently re-evaluated following site-directed mutagenesis of the tRNA to the *M. mazei* PylT. The 3x, 4x, and 5x variants are included as references alongside the Com2-derived variants. All variants were expressed in *E. coli* BL21(DE3) harboring the pET28a_sfGFP150TAG reporter plasmid in the presence of 5 mM LProK and 5 mM nicotinamide. LProK-supplemented conditions are shown in blue and no-ncAA negative controls in gray. Data represent the mean of biological triplicates from a single experiment; error bars indicate standard deviation. Ratios between variants from independent experiments are given in Table S7. Com2_DT and Com2_MbAdapt with the M. mazei PylT correspond to the constructs described in Table S8.

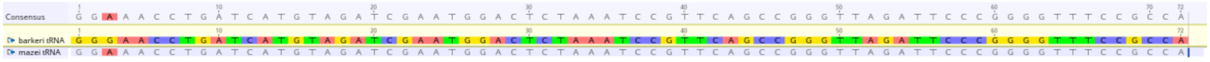


**Figure S10**: Sequence alignment of the *M. barkeri* and *M. mazei* tRNA-Pyl genes. The two sequences differ at a single position: G in M. *barkeri*, A in *M. mazei*, highlighted by a red box.

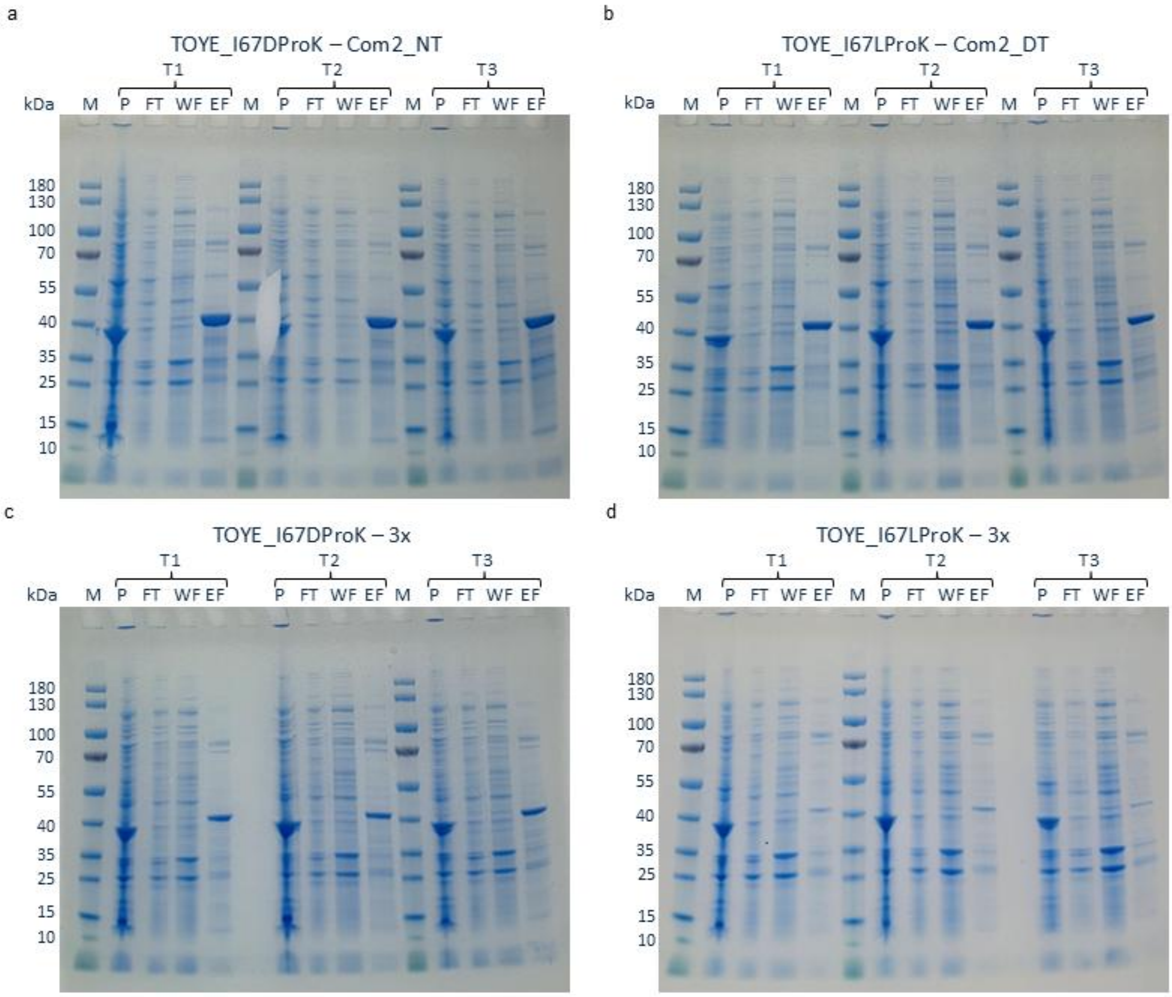


**Figure S11**: SDS-PAGE analysis of TOYE_I67 harboring DProK or LProK incorporated with engineered PylRS variants at 1 mM ncAA concentration. T1–T3 denote biological triplicates; M, PageRuler Prestained protein ladder; P, pellet; FT, flow-through; WF, washing fraction; EF, elution fraction. (**a**) TOYE_I67DProK expressed with the Com2_NT variant. (**b**) TOYE_I67LProK expressed with the Com2_DT variant. (**c**) TOYE_I67DProK expressed with the 3x variant. (**d**) TOYE_I67LProK expressed with the 3x variant.

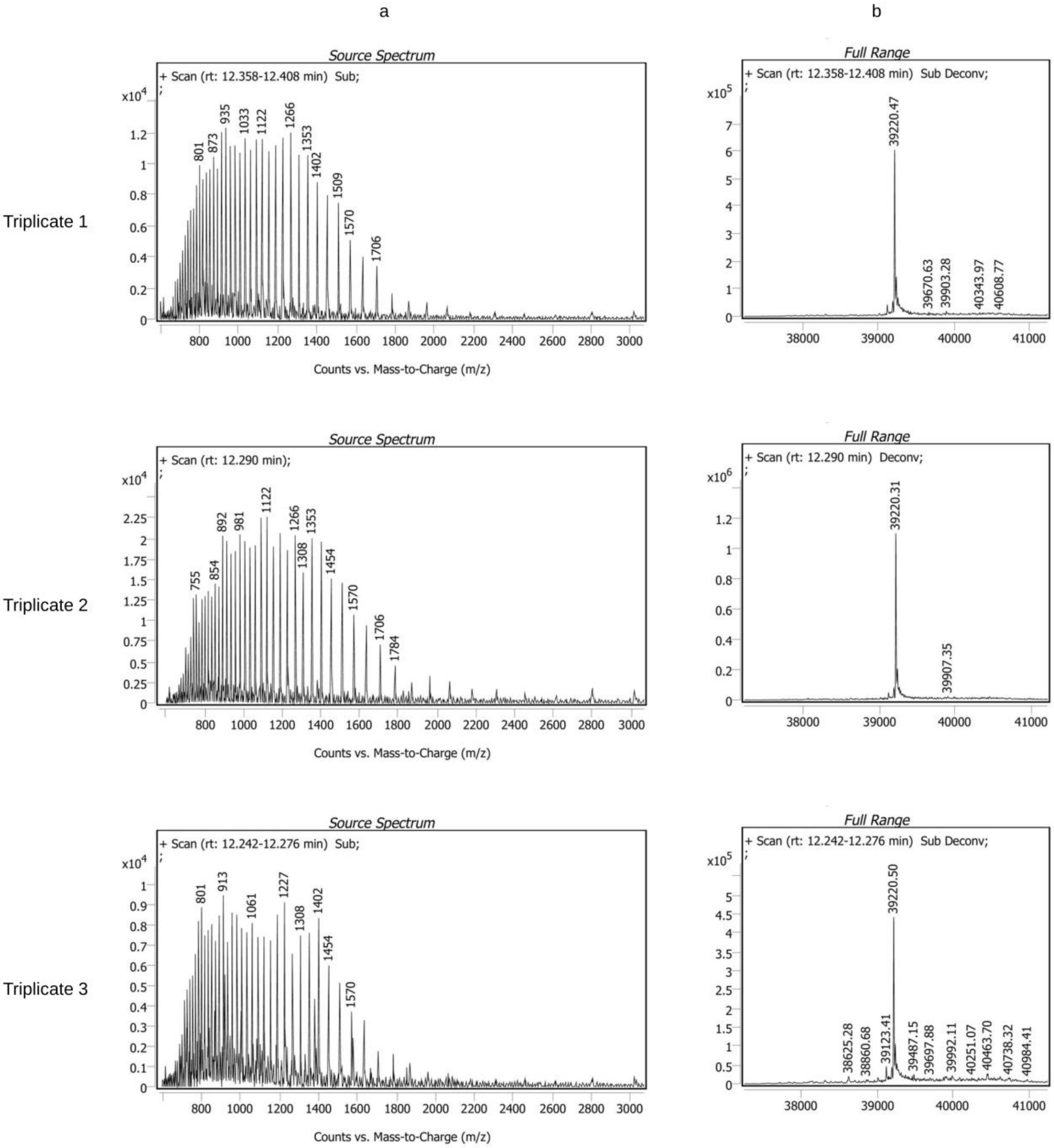


**Figure S12:** LC-MS analysis of TOYE_I67TAG expressed in the presence of LProK using the *M. barkeri*-derived PylRS variant 3x. (**a**) Source (raw) mass spectra and (**b**) corresponding deconvoluted intact-protein mass spectra (Full Range) for three independent biological replicates. The dominant deconvoluted mass observed (39220.3–39220.5 Da) is in good agreement with the calculated mass for full-length TOYE bearing LProK at position 67, lacking the N-terminal methionine (calcd 39219.08 Da), consistent with full-length TOYE carrying one ProK residue.

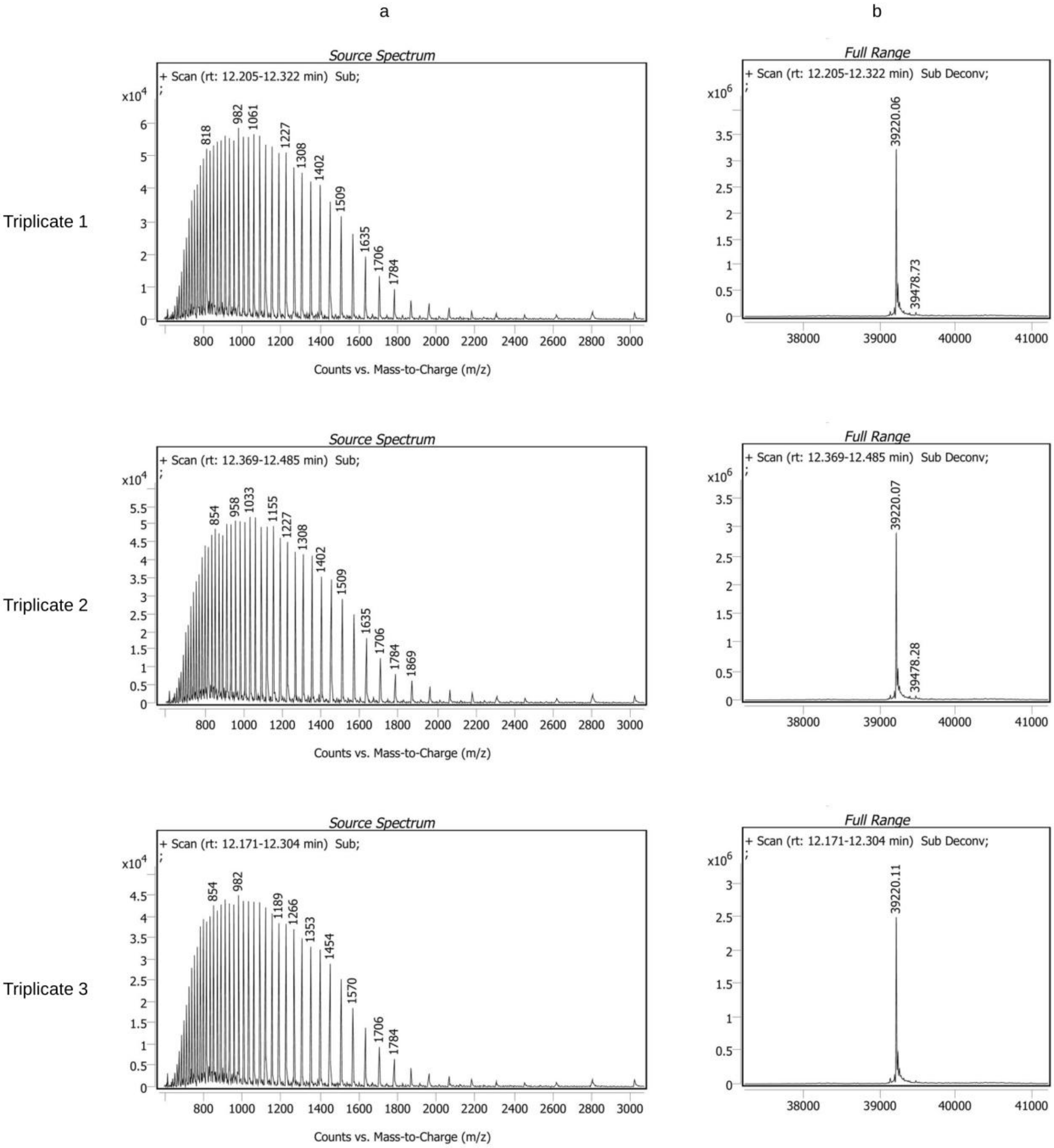


**Figure S13.** LC-MS analysis of TOYE_I67TAG expressed in the presence of LProK using the *M. mazei*-derived PylRS variant Com2_DT. (**a**) Source (raw) mass spectra and (**b**) corresponding deconvoluted intact-protein mass spectra (Full Range) for three independent biological replicates. The dominant deconvoluted mass observed (39220.06–39220.11 Da) closely matches the calculated mass for full-length TOYE bearing LProK at position 67, lacking the N-terminal methionine (calcd 39219.08 Da), consistent with full-length TOYE carrying one ProK residue.

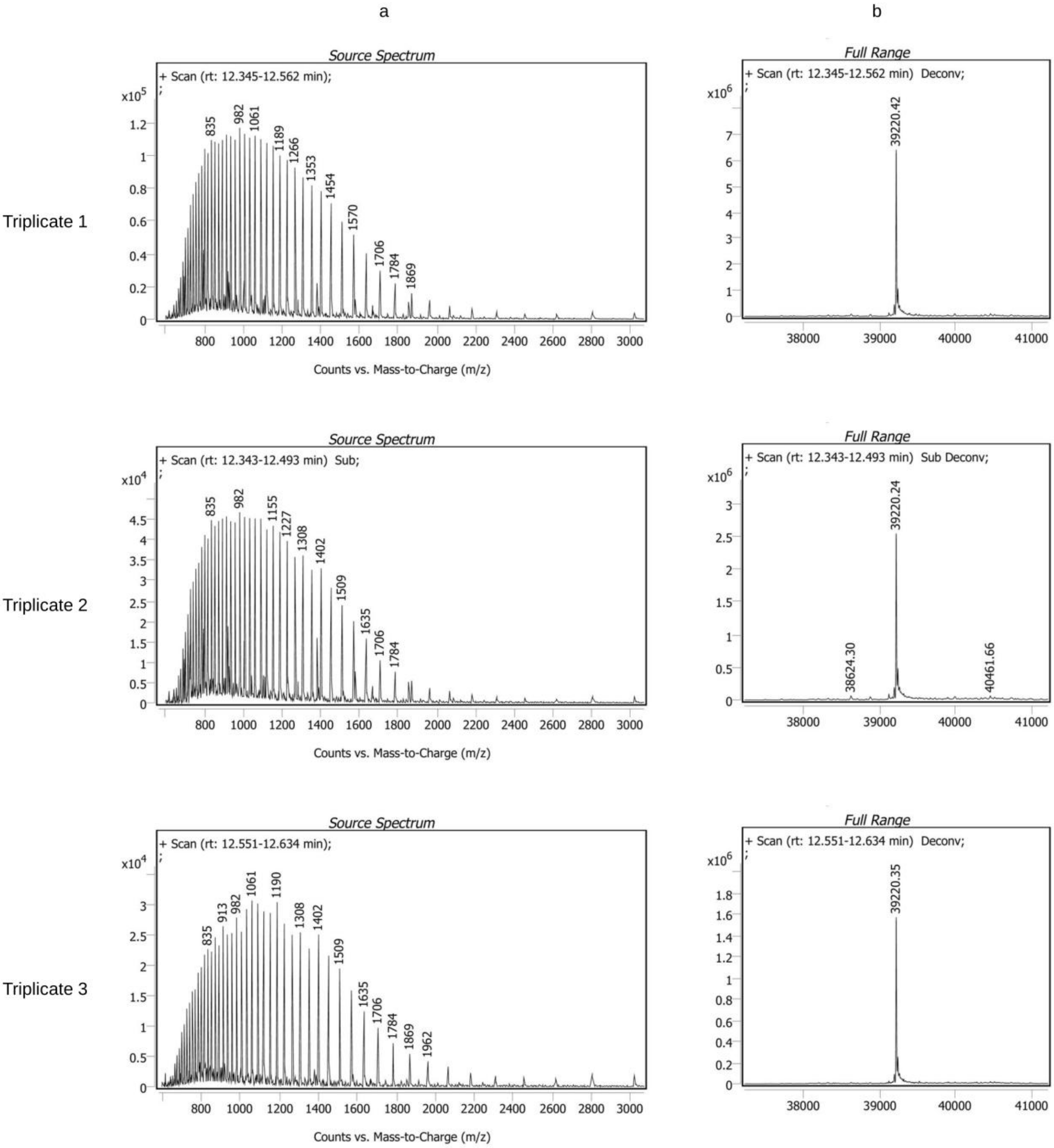


**Figure S14.** LC-MS analysis of TOYE_I67TAG expressed in the presence of DProK using the *M. barkeri*-derived PylRS variant 3x. (**a**) Source (raw) mass spectra and (**b**) corresponding deconvoluted intact-protein mass spectra (Full Range) for three independent biological replicates. The dominant deconvoluted mass observed (39220.2–39220.4 Da) is in good agreement with the calculated mass for full-length TOYE bearing DProK at position 67, lacking the N-terminal methionine (calcd 39219.08 Da), consistent with full-length TOYE carrying one ProK residue.

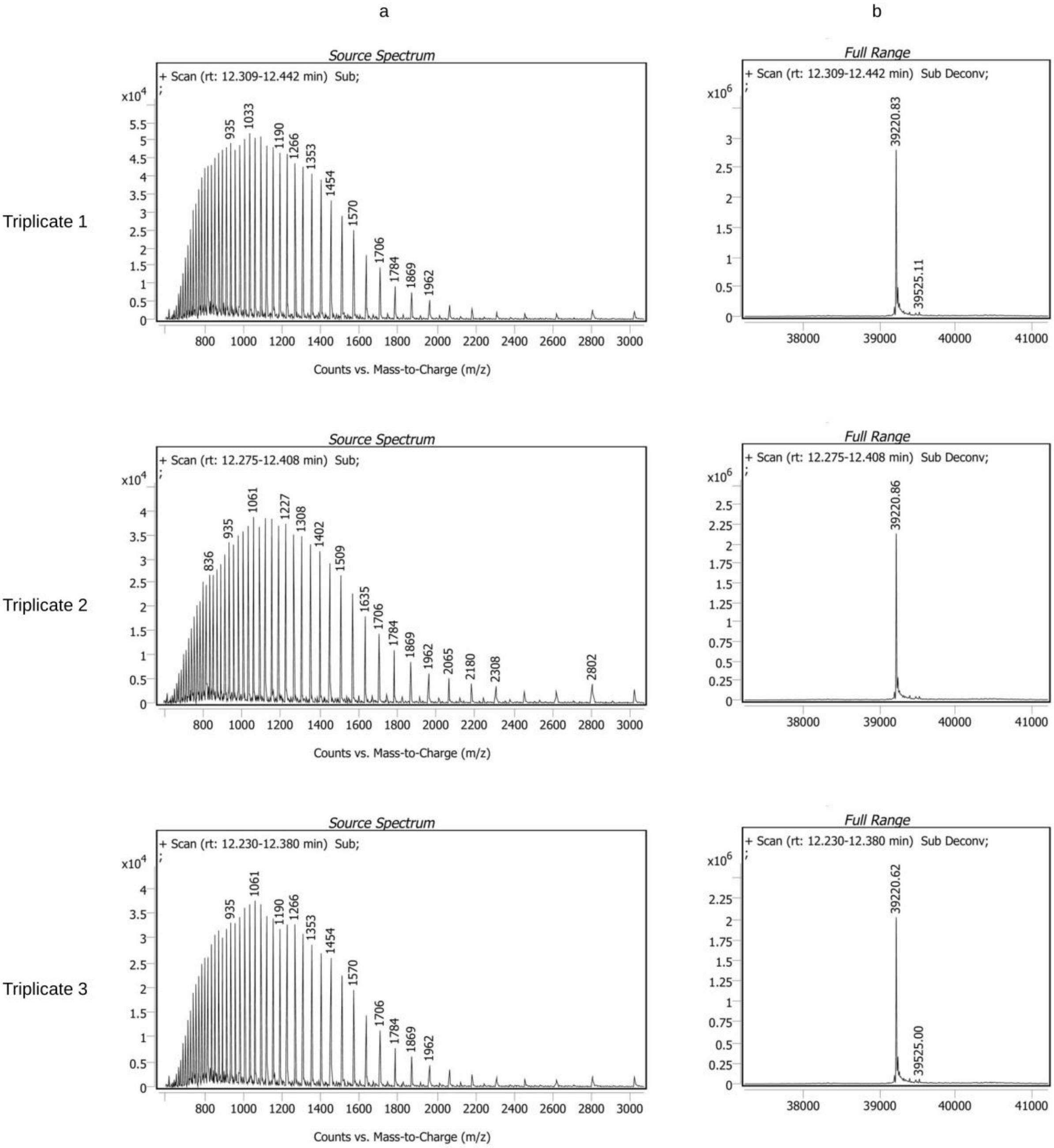



**Figure S15.** LC-MS analysis of TOYE_I67TAG expressed in the presence of DProK using the *M. mazei*-derived PylRS variant Com2_NT. (**a**) Source (raw) mass spectra and (**b**) corresponding deconvoluted intact-protein mass spectra (Full Range) for three independent biological replicates. The dominant deconvoluted mass observed (39220.6–39220.9 Da) is in good agreement with the calculated mass for full-length TOYE bearing DProK at position 67, lacking the N-terminal methionine (calcd 39219.08 Da), consistent with full-length TOYE carrying one ProK residue.
